# Lymphoid organ fibroblasts release IL-33 independently of intrinsic type I interferon signaling and lytic cell death pathways to sustain antiviral CD8 T cell responses

**DOI:** 10.64898/2026.12.01.770216

**Authors:** José A. Villegas, Leonardo Scarpellino, Léa Bernaleau, Anna-Friederike Marx, Elliott M. Bernard, Maeva Delacrétaz, Alexandre Koloschenko, Nagham Alouche, R. Stokes Peebles, Burkhard Ludewig, Petr Broz, Daniel D. Pinschewer, Manuele Rebsamen, Sanjiv A. Luther

## Abstract

Fibroblastic reticular cells (FRC) in T zones of secondary lymphoid organs are the principal sources of interleukin-33 (IL-33), a nuclear alarmin that drives antiviral CD8^+^ T cell expansion and effector differentiation. It remains unclear whether constitutive IL-33 expression in FRC reflects a cell-intrinsic developmental program or requires lymphocyte input, and how IL-33 is released during infection. We observed that IL-33 expression in splenic FRC is established around birth, independently of lymphocytes, consistent with an early, intrinsic fibroblast differentiation program. To investigate the release mechanism, we focused on inflammatory cell death pathways known to be involved in IL-33 release at epithelial barriers. Indeed, we show that components of these pathways are induced in a type I interferon (IFN-I)-dependent fashion in FRC early during lymphocytic choriomeningitis virus (LCMV) infection. In FRC cultures, IL-33 was released upon necroptosis induction and enhanced by IFN-I. In vivo, however, mice deficient in necroptosis (*Ripk3^-/-^ Casp8^-/-^*), pyroptosis (*GsdmACDE^-/-^*), or cell lysis (*Ninj1^-/-^*) showed intact IL-33-dependent CD8^+^ T cell expansion upon LCMV infection. FRC-intrinsic IFN-I receptor signaling was similarly dispensable for this response. Together, these findings indicate that the paradigm of IL-33 release by lytic cell death established at epithelial barriers does not extend to lymphoid organ FRC, which instead may employ alternative release mechanisms that preserve lymphoid organ structure and function during infection.

**Significance:** The immune system relies on cytokines to alert immune cells to danger or regulate their responses, particularly during infections. Interleukin-33 (IL-33) is a nuclear cytokine constitutively produced by barrier tissues such as the skin and the gut where it has been mainly studied. Its release at those sites has been linked to tissue damage and lytic cell death. Less is known on how IL-33 is released from fibroblasts within spleen and lymph nodes where it drives T cell responses. Here we show that the release via inflammatory cell death can be observed in cultured fibroblasts, but not in mice during viral infection, suggesting IL-33 may be released by living cells, thus preserving lymphoid organ structure and function.

## Introduction

Secondary lymphoid organs (SLO), including the spleen and lymph nodes (LN), are the major sites where dendritic cells (DC) present antigens to naïve T cells for immune surveillance and adaptive immune response induction (Qi, Kastenmuller et al. 2014). Both cell types express the chemokine receptor CCR7, which recognizes CCL19 and CCL21 produced by fibroblastic reticular cells (FRC), driving their attraction and colocalization within the T zone (Luther, Tang et al. 2000, Link, Vogt et al. 2007). During immune responses, FRC can regulate T-cell activation and expansion through both constitutively produced and inducible mediators (Buechler and Turley 2018). Among these positive regulators, the IL-1 family cytokine IL-33 stands out as a potent driver of antiviral T cell immunity. It increases the expansion of primed CD8^+^ T cells by 4- to 10-fold, and regulates their differentiation into effectors expressing cytokines such as IFN-γ and TNF-α (Bonilla, Frohlich et al. 2012, Brunner, Serve et al. 2024). Activated T cells express the IL-33 receptor ST2 (IL1RL1) which associates with the more ubiquitous IL-1R accessory chain (Bonilla, Frohlich et al. 2012, Marx, Kallert et al. 2023, Brunner, Serve et al. 2024, Serve and Lohning 2026). Using lymphocytic choriomeningitis virus (LCMV) infection, we previously showed that IL-33 expression by FRC (Aparicio-Domingo, Cannelle et al. 2021) as well as expression of ST2 on CD8^+^ T cells (Bonilla, Frohlich et al. 2012, Baumann, Bonilla et al. 2015, Kallert, Darbre et al. 2017, Brunner, Serve et al. 2024) is required for efficient CD8^+^ T cell expansion. ST2 surface expression becomes detectable on antigen-primed CD8^+^ T cells around day 4 post-infection (pi), with ST2-dependent T cell expansion first being observed around day 6 (Bonilla, Frohlich et al. 2012, Marx, Kallert et al. 2023). Since extracellular IL-33 is rapidly inactivated, (Cayrol and Girard 2022, Serve and Lohning 2026) its secretion by FRC is predicted to occur in parallel with the initial ST2 expression by activated T cells.

Il-33 is constitutively expressed by FRC and lymphatic endothelial cells (LEC) in human and murine LNs (Moussion, Ortega et al. 2008, Pichery, Mirey et al. 2012, Aparicio-Domingo, Cannelle et al. 2021). However, during LCMV infection, FRC- but not LEC-derived IL-33 has been linked to IL-33-dependent antiviral CD8^+^ T cell immunity (Aparicio-Domingo, Cannelle et al. 2021, Marx, Kallert et al. 2023). Currently, little is known about how IL-33 expression in FRC is regulated, or the mechanism underlying its release during antiviral immunity in SLO. These aspects of IL-33 have been most extensively studied in barrier tissues such as lung, intestine, and skin, where it is constitutively expressed mainly by epithelial cells (Cayrol and Girard 2022). At these sites, which are regularly exposed to foreign molecules and pathogens, IL-33 release is associated with extensive inflammation during infection (Serve and Lohning 2026) and allergy (Ohno, Morita et al. 2012).

A distinctive IL-33 feature is its predominantly nuclear localization across all cell types studied (Moussion, Ortega et al. 2008, Cayrol and Girard 2018), presumably controlling better the release of this highly inflammatory molecule (Travers, Rochman et al. 2018). Consistent with the latter, deletion of the IL-33 nuclear localization domain causes cytoplasmic mislocalization and systemic inflammation, associated with runting and early death (Bessa, Meyer et al. 2014).

The findings that prestored IL-33 protein enables rapid release upon cell damage or stress have led to its classification as an ‘alarmin’ and ‘damage-associated molecular pattern’ (DAMP) (Moussion, Ortega et al. 2008). Unlike conventionally secreted cytokines, IL-33 lacks a classical N-terminal signal peptide required for co-translational targeting to the ER and subsequent ER–Golgi trafficking. Instead, full length IL-33 binds to the nuclear chromatin through its N-terminal chromatin-binding domain (Roussel, Erard et al. 2008), while its C-terminal region adopts an IL-1-like cytokine domain responsible for receptor binding (Cayrol and Girard 2018). While passive release during necrosis has long been considered the principal mechanism (Rose, Okragly et al. 2015, Cayrol and Girard 2018), accumulating evidence implicates regulated inflammatory cell death pathways, especially necroptosis (Shlomovitz, Erlich et al. 2019, Sasaki, Asanuma et al. 2021, Luo, Lai et al. 2024), and pyroptosis (Chen, Chen et al. 2022, Yamagishi, Kamachi et al. 2022, Yang, He et al. 2024), as well as non-lytic release mechanisms (Kakkar, Hei et al. 2012, Wang, Huang et al. 2024). Apoptosis, by contrast, is immunologically silent: caspases 3 and 7 cleave and inactivate the IL-33 cytokine domain (Cayrol and Girard 2009).

Extrinsic apoptosis, triggered by Fas or TNF receptor 1, activates caspase 8 which acts as molecular switch between apoptosis and necroptosis (Fritsch, Gunther et al. 2019). Necroptosis was first identified in caspase-8-deficient settings, such as in some viral infections. Without caspase-8 activity, RIPK1 activates RIPK3, which phosphorylates mixed-lineage kinase domain-like pseudokinase (MLKL), leading to DAMP release via MLKL membrane pores and disrupted plasma membranes (Yuan and Ofengeim 2024). Accordingly, caspase-8-deficient mice die from uncontrolled necroptotic inflammation, which concomitant Ripk3 deletion prevents (Kaiser, Upton et al. 2011, Oberst, Dillon et al. 2011). Necroptosis has been related to IL-33 release in mice during vaccination, infection, and allergic responses (Brusilovsky, Rochman et al. 2021, Sasaki, Asanuma et al. 2021, Luo, Lai et al. 2024). In vitro, various cell types release IL-33 upon necroptosis induction with TNF-α plus caspase inhibitors, and this is prevented by RIPK1, RIPK3 or MLKL inhibitors (Shlomovitz, Erlich et al. 2019, Sasaki, Asanuma et al. 2021, Jeon, Gil et al. 2023, Luo, Lai et al. 2024). However, to our knowledge, necroptosis-deficient mouse models have not yet been used to establish a causal link between this pathway and IL-33 release.

Another proposed IL-33 release mechanism is pyroptosis, a necrotic cell death process dependent on gasdermin pores in the plasma membrane (Chen, Chen et al. 2022, Yamagishi, Kamachi et al. 2022, Yang, He et al. 2024). Mice have five gasdermin protein families (GSDM A–E)(Broz, Pelegrin et al. 2020). GSDMD has been implicated in IL-33 release from senescent hepatic stellate cells exposed to microbial cell wall lipids (Yamagishi, Kamachi et al. 2022) and from lung epithelial cells stimulated with the allergen papain (Chen, Chen et al. 2022), whereas GSDMC mediates IL-33 release from intestinal epithelial cells independently of overt cell death (Yang, He et al. 2024). Whether FRC release IL-33 via gasdermin pores remains unknown.

Ninjurin-1 (NINJ1) is a plasma membrane protein that mediates the final step of cell death by driving plasma membrane lysis (Kayagaki, Kornfeld et al. 2021). NINJ1 deficiency or blockade prevents release of large cytoplasmic DAMP in vitro (Ramos, Hartenian et al. 2024), including IL-33 (Kanokogi, Komazawa-Sakon et al. 2026), but in vivo evidence is lacking.

In this study, we used murine FRC lines and several knockout (KO) mouse models to investigate the regulatory requirements for IL-33 expression in spleen and LN FRC. We show that IL-33 expression is an early splenic fibroblast marker regulated independently of lymphocytes or DC. In addition, we analyzed different mouse models to study IL-33 release pathways in splenic FRC during immune response to LCMV. Surprisingly, it occurred independently of type I interferon receptor (IFNAR) signaling, necroptosis, pyroptosis, and NINJ1-dependent lytic cell death. Our findings argue against these inflammatory cell death pathways being required for IL-33 release from FRC and point to alternative secretory pathways, potentially from live cells.

## Results

### IL-33 expression is present in early postnatal FRC precursors develops independently of T or B cells and is not sustained by dendritic cells

FRC of naïve LN and spleen in adult mice constitutively express nuclear IL-33 (Kallert, Darbre et al. 2017, Aparicio-Domingo, Cannelle et al. 2021) but how this IL-33 expression is regulated during spleen and FRC development as well as adult homeostasis is unclear. The splenic white pulp (WP) and their FRC develop largely postnatally in mice, arising from embryonic perivascular precursors (Cheng, Onder et al. 2019) and concomitant to the arrival of most immune cells. Their interaction is critical for FRC growth and differentiation into chemokine-expressing FRC subsets that lead to splenic WP compartmentalization into T versus B cell rich zones (Ngo, Cornall et al. 2001, Schaeuble, Britschgi et al. 2017, Cheng, Onder et al. 2019). Whether IL-33 expression is acquired as part of this lymphocyte-driven maturation program, or arises independently of it, has not been tested yet. To address this, the specificity of two different IL-33 antibodies was first validated by immunofluorescence microscopy (IFM), showing nuclear IL-33 expression in T zones of wildtype (WT) but not *Il33^-/-^* spleens (Figures S1A and B). In postnatal day 2.5 WT spleens, IL-33 protein was already detectable in perivascular FRC within the nascent white pulp regions, co-expressing CCL21, desmin and CD140b (PDGFRβ), while expressing low α-SMA levels, and being interspersed with the first T and B lymphocytes arriving there (Figures 1A-B and S1C). By day 8.5, when T and B cell zones have partially formed, IL-33 was not only in a perivascular localization but throughout T zones, specifically within CCL21^+^ T zone FRC (TRC) but much less in B zone FRC (Figure 1A-B and S1C). At all time points investigated, IL-33 showed a nuclear localization, in contrast to the cytoplasmic CCL21 localization (Figures 1B).

**Figure 1.**
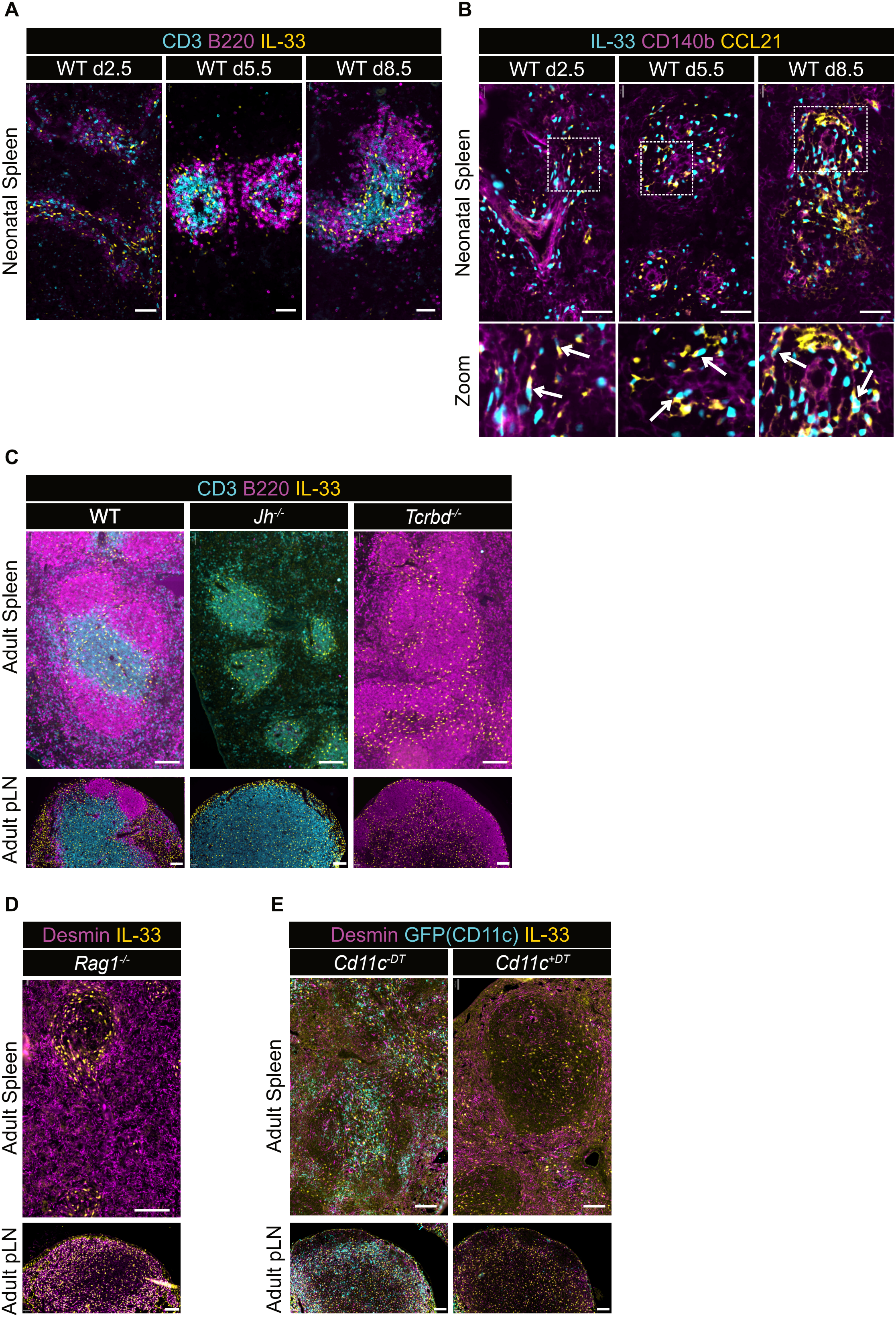
IL-33 protein expression by FRC in spleen and LNs is present in neonatal mice and is independent of T, B or CD11c^+^ cells in adult mice. Immunofluorescence microscopy (IFM) analysis of spleen and peripheral LN (pLN) sections of various mouse strains labelled for IL-33 protein and indicated markers. **A-B)** Spleen sections from day 2.5, 5.5, and 8.5 old WT mice co-stained for **(A)** markers of CD3^+^ T and B220^+^ B cells or **(B)** stromal cells (CD140b and Ccl21). **C-E)** Spleens and pLN from 7-8 weeks old **(C)** wild type (WT), T cell deficient (*Tcrbd^-/-^*), and B cell deficient mice (*Jh^-/-^*) co-stained for CD3^+^ T and B220^+^ B cells; **(D)** T and B cell (*Rag1^-/-^*) deficient mice co-stained for Desmin; **(E)** CD11c-DTR mice depleted of DC using diphtheria toxin (DT) were stained for Desmin and GFP(CD11c). Scale bar: **(A-B)** 50μm, **(C-E)** 100μm. Images are representative for multiple mice (N ≥ 3) and tissues.

As Lymphotoxin(LT)-αβ-expressing B lymphocytes play key roles for the postnatal development of splenic CCL21^+^ TRC and CXCL13^+^ B zone FRC (Ngo, Cornall et al. 2001, Schaeuble, Britschgi et al. 2017), we investigated B cell deficient mice (*Jh^-/-^*) and found that IL-33^+^ FRC were evident within their smaller splenic T zones (Figures 1C and S1D). Similarly, in T cell deficient mice (*Tcrbd^-/-^)* IL-33^+^ TRC-like cells were found in perivascular localizations and close to the WP border (Figures 1C and S1D). *Rag1^-/-^* mice, deficient in both T and B cells, also showed numerous IL-33^+^ desmin^+^ fibroblasts around central arterioles (Figure 1D). Next, we investigated the role of DC in this process as they are critical for establishing and maintaining LN TRC identity (Kumar, Dasoveanu et al. 2015, Alouche, Cannelle et al. 2026). Adult CD11c-DTR mice retained IL-33-expressing TRC following diphtheria toxin (DT)-mediated depletion of CD11c^+^ cells (Figure 1E). Comparable findings were obtained for IL-33 protein expression in adult LN FRC from the various mouse strains cited above (Figures 1C-E). These results indicate that IL-33 expression in splenic FRC is developmentally hardwired rather than being lymphocyte- or DC-dependent.

### LCMV infection increases IL-33 expression in splenic FRC and induces local type I interferon production

LCMV is a non-cytopathic virus that can infect FRC in SLO (Mueller, Matloubian et al. 2007, Scandella, Bolinger et al. 2008), and its clearance requires the destruction of infected cells by virus-specific CD8^+^ T cells around day 8 post-infection (pi) (Fung-Leung, Kundig et al. 1991). Starting already around 4 days pi, FRC-derived IL-33 is critical for virus-specific CD8^+^ T cell expansion and differentiation (Bonilla, Frohlich et al. 2012, Aparicio-Domingo, Cannelle et al. 2021, Marx, Kallert et al. 2023). It remains unclear, however, how IL-33 protein expression and release from FRC are regulated at the tissue and single cell level during the course of infection, and whether direct viral infection of FRC or lytic cell death pathways are involved. In the spleen, WP FRC are a major cell type infected by LCMV, in addition to myeloid cells (Mueller, Matloubian et al. 2007, Scandella, Bolinger et al. 2008, Kallert, Darbre et al. 2017) and therefore we first assessed the effect of FRC infection on IL-33 expression. Spleens were obtained on day 2 to 6 after low dose intravenous LCMV-WE infection, and tissue sections analyzed for LCMV nucleoprotein (NP) expression as a readout of viral propagation. LCMV-NP expression appeared around day 2 in a limited number of WP regions, mainly in the marginal zone and next to IL-33^+^ marginal reticular cells (MRC), a FRC subset in the back of follicles (Figure 2A). Around day 3 pi NP staining was also detected in the interfollicular area and outer TZ, before shifting to central T zones between day 5 and day 6. Intriguingly, these are all areas rich in IL-33^+^ FRC (Figure 2A). Quantification of IL-33 mean fluorescence intensity (MFI) per cell showed that on days 3-5 pi there is a significant increase in the IL-33 MFI among infected FRC compared to non-infected neighboring FRC (Figure 2B). This is in line with previous reports showing a general increase in *Il33* transcripts within LCMV-infected spleens (Bonilla, Frohlich et al. 2012). By day 6 the IL-33 MFI within FRC decreased to levels comparable to naïve tissues (Figure 2B). Interestingly, FRC within WP regions devoid of detectable LCMV-NP, at least in the plane of section investigated, had an increased IL-33 MFI compared to WP regions of uninfected mice (Figure 2B), implying that independently of LCMV presence close-by, FRC are activated leading to IL-33 protein accumulation within FRC. At the cellular level, TRC harboring both replicating LCMV and nuclear IL-33 protein were frequently observed (Figure S2A). At no point did we detect cytoplasmic or extracellular IL-33 indicative of prominent IL-33 release, nor obvious disruption of the desmin^+^ TRC and MRC network around day 4-6 pi (Figure 2A and S2A), when IL33-driven T cell expansion is expected to occur (Bonilla, Frohlich et al. 2012, Marx, Kallert et al. 2023).

**Figure 2.**
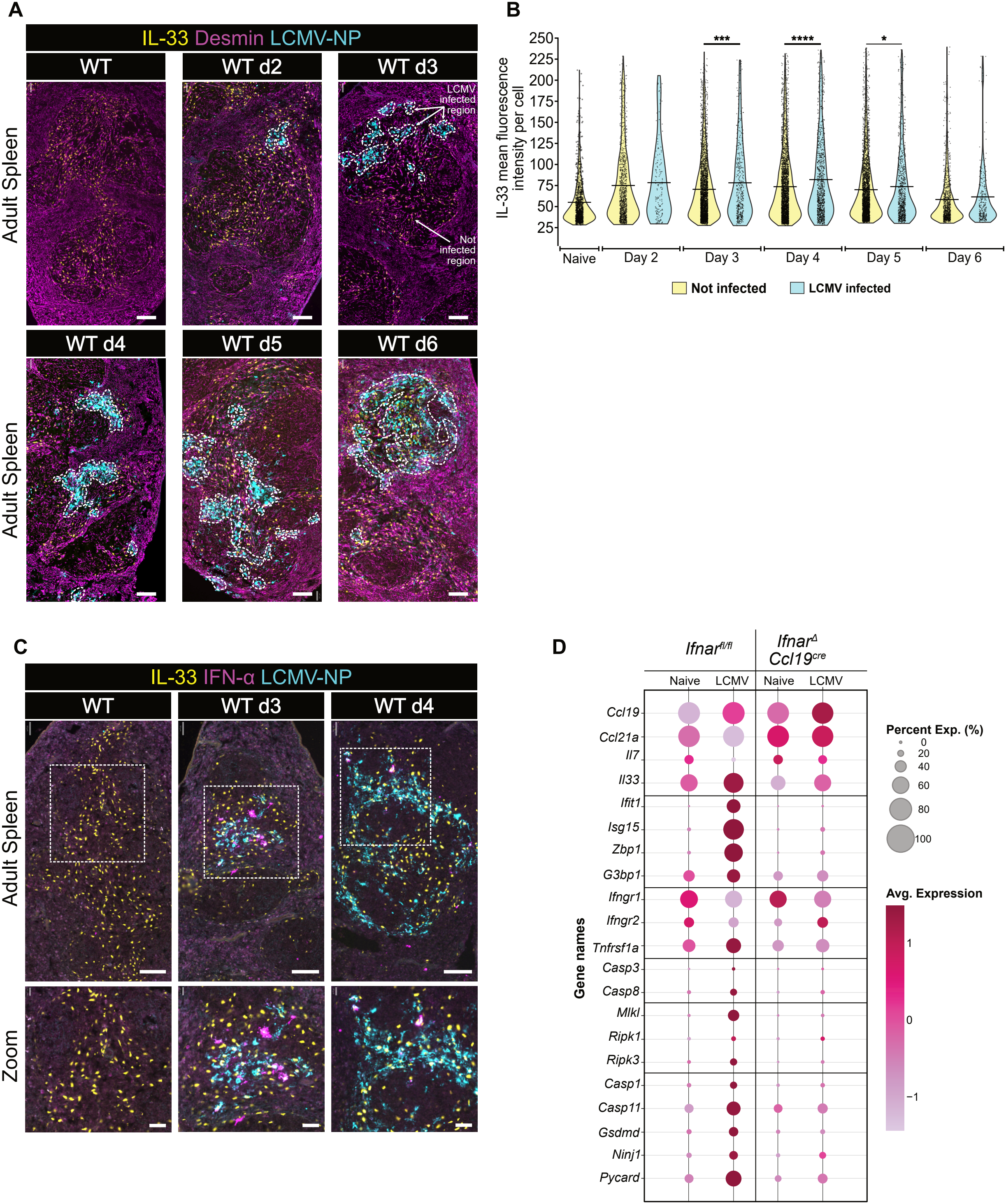
LCMV infection upregulates IL-33 expression and induces a type I interferon response in FRC. **A)** Spleen sections from adult WT mice harvested at day 0, and from day 2-6 after intravenous (iv) LCMV-WE infection (200pfu) were stained with IL-33, Desmin and LCMV-NP followed by IFM analysis. **B)** IL-33 mean fluorescence intensity (MFI) quantification per cell on histological images depicted in **(A)**. **C)** Spleen sections from WT mice at day 0, 3 and 4 after iv LCMV-WE infection stained with IL-33, IFN-α and LCMV-NP. Bottom images are magnification of the corresponding images. **D)** Dot plot of expression of selected gene transcripts in single cell mRNA analysis of pLN-derived FRC (CD45-PDPN^+^EYFP^+^) from *Ifnar1^Δccl19cre^* or littermate control mice, either naïve or on d3 after subcutaneous LCMV-Arm infections. Dot size represents the percent of cells expressing the genes and color represents the average expression of each indicated gene. Statistical analysis was performed using Student’s t test in **(B)**. **A-C)** N≥4, **D)** Pooled data from 2 independent experiments; n=4-6. Scale bars: 100μm.

LCMV infection is tightly linked to an early type I interferon (IFN-I) response (van den Broek, Muller et al. 1995), with low dose acute LCMV infection leading to transcriptional changes in interferon-regulated genes within the spleen on day 2 pi (Casella, Domenjo-Vila et al. 2023) or LN on day 3 pi (Perez-Shibayama, Islander et al. 2020). Indeed, in our LCMV-WE infected spleens, cells with large amounts of intracellular IFN-α protein were observed on day 3 and, to a lesser extent, on day 4 pi, always in close proximity to LCMV-NP^+^ cells and IL-33^+^ TRC (Figure 2C). Thus, the IFN-I peak appeared to occur shortly before the expected IL-33 release period and thus may represent an important signal triggering its secretion from WP FRC, either directly or indirectly. FRC are highly responsive to IFNα/β signals, which are critical for efficient CD8^+^ T cell expansion, effector differentiation and LCMV control in a subcutaneous infection system leading predominantly to a LN response (Perez-Shibayama, Islander et al. 2020). In addition, IFN-I is known to induce the expression of necroptosis- and pyroptosis-related molecules (Li, Guo et al. 2018, Sarhan, Liu et al. 2019), which in epithelial cells have been implicated in IL-33 release (Shlomovitz, Erlich et al. 2019, Chen, Chen et al. 2022).

To determine the transcriptional changes induced by both LCMV infection and IFN-I on FRC, we re-analyzed a publicly available single cell mRNA dataset (Perez-Shibayama, Islander et al. 2020) that includes LN FRC from naïve versus day 3 LCMV-Armstrong (Arm) infected mice, with FRC either expressing or not IFNAR (*Ifnar1^fl/fl^* control versus *Ifnar1^Δccl19cre^* mice) (Figure 2D). We observed that IFNAR-proficient FRC populations reacted to infection with prominent changes in cytokines classically expressed by TRC, including upregulation of *Ccl19* and *Il33*, and downregulation of *Ccl21* and *Il7* (Figure 2D). In IFNAR-deficient FRC, less *Il33* transcripts were observed, both in naïve and infected mice, relative to their littermate controls, while *Ccl19* and *Ccl21* were more highly expressed in both IFNAR-deficient settings (Figure 2D). As expected (Perez-Shibayama, Islander et al. 2020), FRC showed an interferon signature upon LCMV infection, including increased expression of *Ifit1, Isg15, Zbp1* and *G3bp1*, that was abolished in IFNAR-deficient FRC (Figures 2D and S2B). To determine whether IFNAR signaling in FRC upregulates components of the pathways related to IL-33 release or inactivation, we inspected the expression of genes typically involved in the activation of apoptosis (*Casp3, Casp8*), necroptosis (*Mlkl, Ripk1, Ripk3*), pyroptosis (*Casp1, Casp11, Gsdmd, Pycard/Asc*) and lytic cell death (*Ninj1*). While very few FRC showed expression of apoptotic caspases upon LCMV infection, 30-50% of FRC upregulated transcripts of inflammatory cell death pathways, including *Mlkl*, *Casp11* and *Gsdmd*, with their expression being tightly controlled by IFNAR-signaling in FRC (Figure 2D). Other genes responsible for pyroptotic pore formation like *Gsdma/c/e* were poorly expressed in FRC of infected LN (Figure S2B). Together, these results indicate that IFN-I can regulate IL-33 expression in naïve and activated LN FRC, and that IFN-I signaling not only drives FRC into an antiviral state but also induces changes in the expression of IL-33 and of cell death pathway components previously reported to be implicated in IL-33 release (Rose, Okragly et al. 2015, Shlomovitz, Erlich et al. 2019, Sasaki, Asanuma et al. 2021, Chen, Chen et al. 2022, Yamagishi, Kamachi et al. 2022, Jeon, Gil et al. 2023, Yang, He et al. 2024). Since we had not detected by histology a disruption of the FRC network that would hint at marked FRC death in day 3 LCMV-infected splenic tissue sections (Figure 2A), these findings raised the possibility that only a minority of FRC may undergo inflammatory cell death.

### Neither LCMV infection nor proinflammatory stimuli trigger IL-33 release from a LN FRC cell line in vitro

To identify mediators and pathways involved in IL-33 release from FRC, we established short-term primary FRC cultures and FRC lines from LN of either *Il33^gfp/+^* reporter or IL-33 deficient (*Il33^gfp/gfp^*) mice. In *Il33^gfp/+^* heterozygous mice, the intact allele permits IL-33 production, whereas the targeted allele reports *Il33* expression through GFP. In *Il33^gfp/+^* primary FRC cultures, IL-33-GFP was detectable at 48h but declined thereafter and was undetectable by day 7 (Figure S3A), similar to established *Il33^gfp/+^* FRC lines (Figure S3B). These findings suggest that *Il33* transcription is poorly maintained in culture. Surprisingly, despite this loss of reporter fluorescence, staining with the two different anti-IL-33 antibodies yielded nuclear and perinuclear signals, respectively, including in the IL-33 deficient FRC line (IL33^-/-^, corresponding to *Il33^gfp/gfp^*). Of note, the absence of detectable IL-33 protein in homozygous *Il33^gfp/gfp^* mice has previously been documented by western blot analysis on lung tissue (Oboki, Ohno et al. 2010), and by histology, flow cytometry or ELISA for LN (Aparicio-Domingo, Cannelle et al. 2021) or spleen stromal cells (Figure S1)(Kallert, Darbre et al. 2017). Thus, we concluded that the protein staining with these two IL-33 antibodies is not reliable in cultured cells, consistent with a previous report (Cayrol and Girard 2018).

To restore IL-33 expression in cultured FRC, we used lentiviral transduction to generate *Il33^-/-^* LN FRC lines stably expressing a full-length murine IL-33. The transgene (tg) was either untagged (FRC-IL33tg), or bearing a C-terminal hemagglutinin (HA)-tag (FRC-IL33tg-HA). FRC lines transduced with an empty vector served as negative controls (FRC-EV). Both IL-33 transduced cell lines showed strong nuclear IL-33 protein staining, while EV control cells lacked IL-33 signals, as expected (Figure 3A). Antibodies to HA confirmed the nuclear IL-33-HA localization by IFM (Figure 3A). The specificity of IL-33 protein detection was further validated by ELISA on supernatants (SN) obtained from these cell lines lysed by repeated freeze-thaw cycles (Figure 3B). Importantly, non-transduced *Il33^gfp/+^* and *Il33^-/-^* cell lines did not produce any detectable signal for endogenous IL-33, while we observed robust IL-33 protein expression in SN of both IL-33 transduced cell lines upon lysis (Figure 3B).

**Figure 3.**
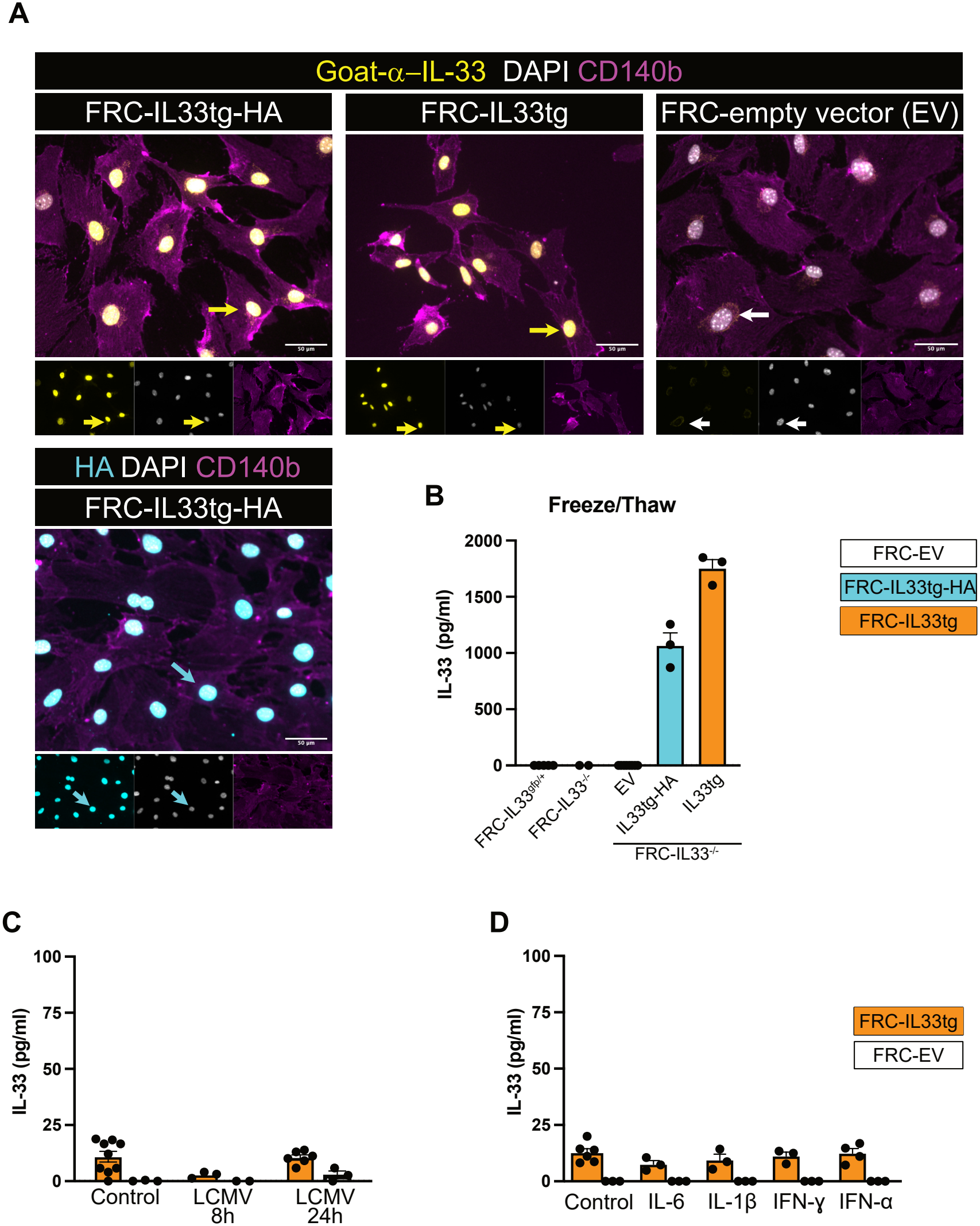
In vitro, FRC necrosis but not LCMV infection or inflammatory cytokines lead to IL-33 release. Analysis of pLN FRC cell lines generated from *Il33*^gfp*-/-*^ mice and transduced with a viral vector containing either a full-length murine IL-33 (mIL-33) without tag (FRC-IL33tg), mIL-33 containing a C-terminal HA-tag (FRC-IL33tg-HA), or an empty vector (FRC-EV) negative control. **A)** Representative IFM images with staining of indicated markers. Arrows point to nuclear staining for IL-33, HA or IL-33 absence. **B-D)** mIL-33 ELISA analysis on cell culture SN of the indicated cell lines and conditions: **B)** SN collected after necrosis induced by two cycles of freeze and thaw. As comparison, two non-transduced cell lines generated from axillary, brachial and inguinal pLN of either *Il33^gfp/+^* or *IL-33*/*^-/-^* mice are shown. **C)** SN collected 24h after LCMV infection or **D)** 24h after stimulation with IL-6, IL-1β, IFN-γ or IFN-α. Data are representative of at least 2 independent experiments. Data are expressed as mean ± SEM.

To determine whether LCMV infection alters IL-33 protein stability, localization or release, we used the FRC-IL33tg line. At 24h post LCMV infection, intracellular IL-33 staining remained restricted to the nucleus and was comparable between infected and uninfected cells (Figure S3C). By ELISA, no increase in secreted IL-33 protein was detected at 8h or 24h pi (Figure 3C). Given that LCMV is a negative-strand RNA virus, we next tested whether TLR3/RIG-I pathway activation replicates these findings (Zhou, Cerny et al. 2010). Exposure of IL-33-transduced FRC to 5’pppRNA or Poly(I:C) to activate RIG-I or TLR3, respectively, did not lead to detectable IL-33 accumulation in culture SN (Figure S3D). Thus, LCMV infection of FRC per se does not seem to trigger measurable IL-33 release, consistent with our in vivo observations of FRC co-expressing viral proteins and IL-33.

Previous studies have reported IL-33 release from epithelial cells exposed to extracellular ATP and from fibroblasts subjected to mechanical stress (Kouzaki, Iijima et al. 2011, Kakkar, Hei et al. 2012). Thus, we treated FRC-IL33tg cells with ATP or Yoda1, a chemical agonist of the mechanosensitive ion channel, Piezo1, which activates downstream pathways including the YAP/TAZ transcription factors (Pathak, Nourse et al. 2014). However, neither of the two signals led to increased extracellular IL-33 after 24h of treatment (Figure S3E). As IL-33 release triggers may act indirectly on FRC during acute LCMV infection, such as via the expression of different pro-inflammatory cytokines by activated immune cells localizing next to IL-33^+^ FRC (Casella, Domenjo-Vila et al. 2023), we incubated FRC-IL33tg with either IL-6, IL-1β, IFN-γ or IFN-α for 24h, but none of them led to detectable IL-33 release (Figure 3D). In summary, when tested in isolation, many described factors leading to IL-33 release in cell types found in non-lymphoid organs appear to be inactive on our LN FRC line.

### Necroptosis induces IL-33 release from FRC in vitro

Necroptosis has been associated with IL-33 release in different contexts (Shlomovitz, Erlich et al. 2019, Brusilovsky, Rochman et al. 2021, Sasaki, Asanuma et al. 2021, Luo, Lai et al. 2024). Given that IFN-I can induce necroptosis-associated genes (Figure 2D) (Thapa, Nogusa et al. 2013), we first analyzed the effect of IFN-α on the expression of key proteins involved in this pathway, namely MLKL and RIPK3, using western blot analysis. FRC-IL33tg cells constitutively expressed high levels of RIPK3 protein, that remained unchanged following IFN-α stimulation (Figure 4A). In contrast, MLKL levels were barely detectable in unstimulated cells but strongly increased after IFN-α treatment (Figure 4A). We next induced necroptosis by treating FRC-IL33tg cells for 3h with a mix containing TNF-α as well as pan-caspase and IAP (inhibitor of apoptosis proteins) antagonists, with or without prior IFN-α treatment. IL-33 quantification in FRC culture SN showed that necroptosis induction in absence of IFN-α induced significant IL-33 release which correlated with approximately 50% of FRC dying, as detected using a lactate dehydrogenase (LDH) assay (Figure 4B-C). IFN-α pre-treatment of FRC for 24h promoted a much higher IL-33 release compared to necroptosis inducers alone, and it was accompanied by more than 80% FRC death (Figure 4B-C). Adding necrostatin-1 (Nec-1), a RIPK1 inhibitor, to the necroptosis mix led to a significant reduction in IL-33 release and cell death (Figure 4D-E), confirming that we had effectively induced necroptosis in the previously described assays.

**Figure 4.**
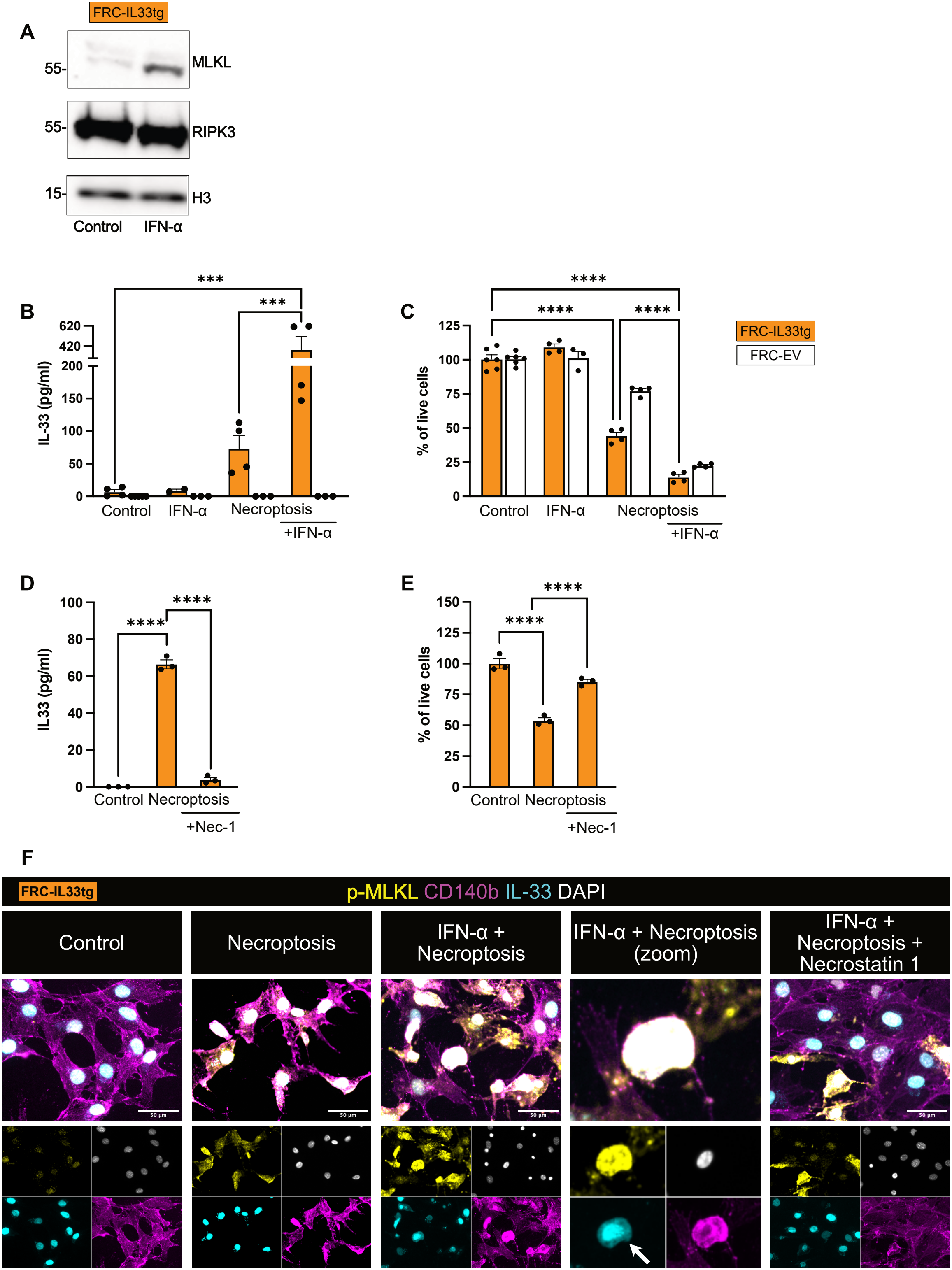
In vitro, necroptosis induces IL-33 release from FRC lines. **A)** Immunoblot for MLKL and RIPK3 protein in lysates of FRC-IL33tg cells stimulated for 24h with IFN-α or unstimulated. **B, D)** ELISA for IL-33 protein levels or **C, E)** lactate dehydrogenase (LDH) activity analysis of culture SN from FRC-IL33tg versus FRC-EV cell lines, either untreated or after the indicated treatment. **B-C)** IFN-α for 24h or, necroptosis mix for 3h with or without 24h pre-stimulation with IFN-α. **D-E)** necroptosis mix for 3h with or without the necroptosis inhibitor Necrostatin-1 (Nec-1). **F)** Representative IFM images showing p-MLKL and IL-33 expression and localization in FRC-IL33tg cells treated with Necroptosis mix, with or without IFN-α pre-treatment and Necrostatin-1. Top row shows 4-color images, and bottom row the single-color images. Necroptosis mix: inhibitor for apoptosis proteins (AZD5582) and pan-caspases (zVAD-fmk) along with TNF-α. Data are representative of at least 2 independent experiments. Data are expressed as mean ± SEM. Statistical analysis for **B-E)** ANOVA with Sidak’s multiple comparisons test.

Having identified necroptosis as an IL-33 release mechanism in LN FRC in vitro, we aimed next to visualize the process of lytic cell death and IL-33 relocalization at early time points. We used IF microscopy to label the activated, phosphorylated MLKL (p-MLKL) form along with IL-33 protein in the FRC-IL33tg line. 3h after necroptosis induction, FRC showed morphological changes such as a partial retraction of cell processes, and we detected marked intracellular p-MLKL expression, which was further upregulated by IFN-α pre-treatment (Figure 4F). Necrostatin-1 co-treatment partially prevented this p-MLKL increase and preserved a more fibroblast-like cell morphology (Figure 4F). No differences in IL-33 staining were observed upon necroptosis induction, with or without necrostatin-1, with occasional vesicular staining in perinuclear localization being observed independently of IL-33 transduction (Figure S3B). In contrast, necroptotic FRC pretreated with IFN-α showed a striking cytoplasmic IL-33 labeling, in IL-33tg but not control FRC (Figure 4F, white arrow), presumably showing translocation of nuclear IL-33 into the cytoplasm before its extracellular release. The cytoplasmic IL-33 appeared as non-vesicular and quite diffuse staining pattern, with the highest IL-33 labeling still remaining within a well-defined nucleus. This cytoplasmic IL-33 staining was prevented upon Necrostatin-1 treatment, pointing to a necroptosis-dependent mechanism. Together, our results provide evidence that necroptosis, but not viral infection or inflammatory cytokines, can act as a potent trigger of IL-33 release from LN FRC in vitro.

### Necroptosis, pyroptosis and IFNAR are dispensable for IL-33 dependent T-cell expansion after LCMV infection in mice

To study the role of necroptosis in infection-induced IL-33 release in vivo, we used mice lacking both RIPK3 and caspase-8 (*Ripk3^-/-^Casp8^-/-^*). These mice were infected with LCMV-WE at a young age when their splenic WP regions along with IL-33-expressing TRC appeared normal (Figure S4A) and were not yet characterized by the lymphoaccumulative disorder (Kaiser, Upton et al. 2011, Oberst, Dillon et al. 2011). We assessed antiviral CD8^+^ T-cell responses on day 8 after intravenous LCMV-WE infection, when their dependence on IL-33 is typically evident (Bonilla, Frohlich et al. 2012, Aparicio-Domingo, Cannelle et al. 2021). Thus, we used the expansion and cytokine expression of virus-reactive T cells as an indirect measurement of IL-33 extracellular availability (Bonilla, Frohlich et al. 2012, Aparicio-Domingo, Cannelle et al. 2021, Marx, Kallert et al. 2023). Surprisingly, the number of CD8^+^ T cells specific to the LCMV epitopes gp33 and gp276 was not altered in spleens of *Ripk3^-/-^ Casp8^-/-^* mice relative to littermate *Ripk3^-/-^ Casp8^+/+^* heterozygous mice or WT controls (Figures 5A-B and Figures S4B-C). Similarly, the CD8^+^ effector T cell function was not changed, as assessed by their capacity to co-produce IFN-γ and TNF-α (Figure 5C and Figure S4B).

**Figure 5.**
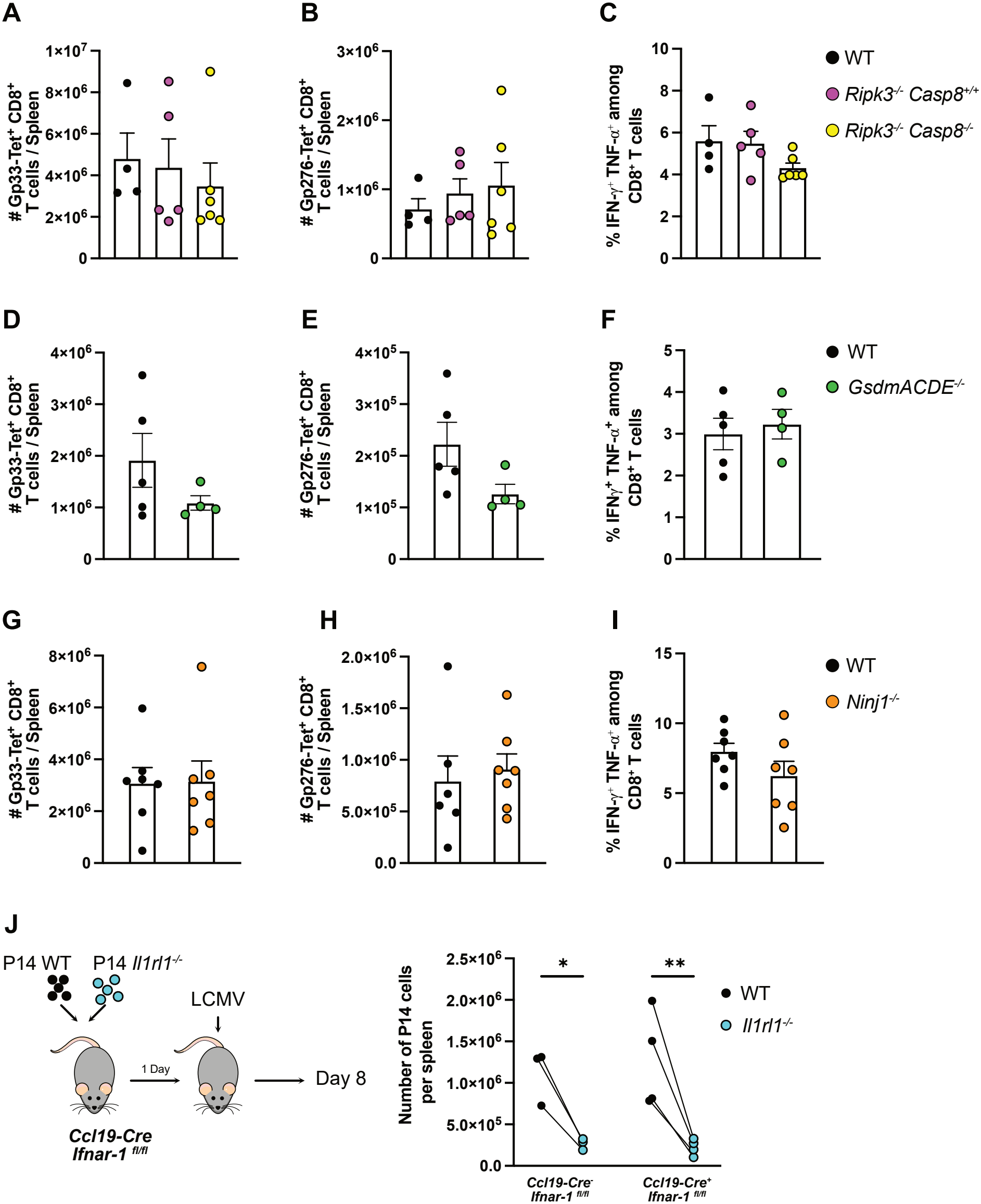
IL-33 release from splenic FRC during LCMV infection occurs independently of necroptosis, pyroptosis, lytic cell death or IFN-αβ receptor signaling in FRC. Flow cytometric analysis of LCMV-specific CD8^+^ T cells from spleens on day 8 after iv LCMV-WE infection in the indicated strains: A-C) *Ripk3^-/-^ Casp8^+/+^* versus *Ripk3^-/-^ Casp8^-/-^* littermates and WT non-littermates, **D-F)** WT versus *GsdmACDE^-/-^ mice or G-I) WT versus Ninj1^-/-^* mice. Absolute numbers of CD8^+^ T cells labelled with **A, D, G)** Gp33 tetramer or **B, E, H)** Gp276 tetramer. **C, F, I)** Frequencies of CD8^+^ T cells producing intracellular IFN-γ and TNF-α protein, upon restimulation in vitro with viral peptides. **J)** Analysis of co-transferred P14 WT (CD45.1/1) versus *P14 Il1rl1^-/-^* (CD45.1/2) cell expansion in *Ifnar*^Δccl19cre*+*^ and their littermate *Ifnar^Δccl19cre-^* control mice. **A-C,G-I)** Data pooled from 2 independent experiments with a total of n≥4. **D-F, J)** Shown is one out of two representative experiments. Statistical analysis in **A-C)** one way ANOVA test, **D-E)** Mann-Whitney test, **J)** one-way ANOVA with Tukey’s post-test. Data are expressed as mean ± SEM.

Next, we tested whether IL-33 release from FRC depends on pyroptotic cell death known to liberate small-size cytokines of the IL-33 family, like IL-1β and IL-18, via gasdermin pores, independently of Ripk3 and Caspase 8 function (Ramos, Hartenian et al. 2024). To that end, we measured the LCMV-specific CD8^+^ T cell response in mice lacking all pore-forming molecules of the gasdermin family (*GsdmACDE^-/-^*). Antiviral CD8^+^ T cells expanded similarly in *GsdmACDE^-/-^* mice and WT controls, and showed no difference in the production of IFN-γ and TNF-α (Figures 5D-F and Figure S4D). Finally, we tested mice deficient in Ninjurin-1 (*Ninj1^-/-^*) as this molecule acts as the final executioner of membrane rupture for several known lytic cell death pathways, including pyroptosis and ferroptosis, and liberates larger DAMP and nucleic acids (Kayagaki, Kornfeld et al. 2021, Ramos, Hartenian et al. 2024). Upon LCMV-WE infection, the proportion and number of gp33^+^ and gp276^+^ CD8^+^ T cells were comparable in *Ninj1^-/-^* and WT control mice, as were their capacity to co-produce IFN-γ and TNF-α (Figure 5G-I and Figure S4E). These findings suggest that sufficient IL-33 likely remains available to support antiviral T-cell expansion despite disruption of the various inflammatory cell death pathways including necroptosis, pyroptosis, or general cell lysis.

Given the IFNAR-dependent induction of cell death pathway components in FRC (Figure 2D), we next focused on the potential role of IFN-I acting upstream of IL-33 release. Reduced expansion and effector differentiation of virus-specific T cells within draining LNs has been associated with IFNAR signaling in FRC (Perez-Shibayama, Islander et al. 2020) and independently with IL-33 release from FRC (Aparicio-Domingo, Cannelle et al. 2021), raising the possibility that these effects are mechanistically linked. To specifically test whether IFNAR signaling is affecting FRC-derived IL-33 release, we co-transferred comparable numbers of WT and ST2-deficient (*Il1rl1^-/-^*) LCMV-gp33-specific P14 T cells into either FRC-specific IFNAR-deficient mice (*Ifnar^Δccl19cre^*) or WT (*Ifnar*1^fl/fl^) control mice and infected them with LCMV-WE (Figure 5J). Our hypothesis was that if FRC-derived IL-33 release is triggered by IFNAR signaling or any downstream pathway in FRC, the competitive expansion advantage of WT over ST2-deficient P14 cells would be diminished in IFNAR-deficient recipients. However, WT P14 cell expansion was comparable between *Ifnar^Δccl19cre^* and *Ifnar^fl/fl^* control recipients (Figure 5J), consistent with previous observations following intravenous LCMV-clone 13 infection (Marx, Kallert et al. 2023). Moreover, in both recipient groups ST2-deficient P14 cells expanded less than their co-transferred WT counterparts (Figure 5J). The ST2-dependent expansion advantage was therefore retained despite IFNAR deletion in FRC. These findings indicate that FRC-intrinsic IFNAR signaling is dispensable for FRC-derived IL-33 release and ST2-dependent expansion of virus-specific T cells in vivo.

## Discussion

IL-33, whose functions are highly context-dependent, has been studied mainly in epithelial barrier cells, where tissue damage or stress triggers its release thereby acting on innate immune cells for rapid secretion of effector cytokines. Mechanistic insight into its release comes largely from in vitro work with limited in vivo validation and points mainly to lytic cell death (Shlomovitz, Erlich et al. 2019, Momota, Nagayama et al. 2020, Chen, Chen et al. 2022, Kanokogi, Komazawa-Sakon et al. 2026). Here we investigated IL-33 expression, localization and release in FRC of SLO, which remain poorly defined despite their critical role in adaptive immunity to pathogens (Bonilla, Frohlich et al. 2012, Kallert, Darbre et al. 2017, Aparicio-Domingo, Cannelle et al. 2021) and allergens (Oboki, Ohno et al. 2010, Brusilovsky, Rochman et al. 2021). We show that IL-33 expression in FRC is established early in development and is maintained independently of neighboring lymphocytes or DC. Upon LCMV infection, IFN-I drove broad transcriptional changes in FRC, including increased expression of IL-33 and of lytic cell death components. Although necroptosis efficiently induced IL-33 release from cultured FRC, disrupting necroptosis, pyroptosis or cell lysis in mice did not detectably impair antiviral CD8^+^ T-cell responses. Moreover, the ST2-dependent expansion advantage of antiviral T cells persisted after IFNAR deletion in FRC. Together with the absence of marked FRC loss in situ, this suggests that FRC may release IL-33 during infection via a few dying cells and/or via non-lytic mechanisms.

We observed nuclear IL-33 expression by FRC of murine spleens as early as day 2.5 after birth, in perivascular FRC of the nascent WP regions; this appears to be the same population that gives rise to both T and B zone FRC subsets (Schaeuble, Britschgi et al. 2017, Cheng, Onder et al. 2019). In adult spleen and LN, IL-33 expression is largely restricted to TRC and MRC, with minimal expression in B zone FRC (BRC), in both mice and humans (Pichery, Mirey et al. 2012, Kallert, Darbre et al. 2017, Aparicio-Domingo, Cannelle et al. 2021), suggesting BRC differentiation entails IL-33 downregulation. This pattern likely reflects positioning: IL-33^+^ MRC sit alongside vascular sinuses and their macrophages, where blood or lymph first enters the organ, while IL-33^+^ TRC localize near resident and immigrating DC as well as naive and primed T cells (Mempel, Henrickson et al. 2004, Qi, Kastenmuller et al. 2014), placing IL-33^+^ subsets closest to incoming pathogens and early inflammatory signals. Notably, this homeostatic IL-33 expression by TRC and MRC was found to be independent of both DC and lymphocytes, unlike the constitutive chemokine expression of FRC subsets, which depends strongly on sustained DC/B cell-derived signals such as LT-αβ (Ngo, Cornall et al. 2001, Schaeuble, Britschgi et al. 2017), TNF-α (Ngo, Korner et al. 1999), Clec-2 (Acton, Farrugia et al. 2014) and Jagged-1 (Alouche, Cannelle et al. 2026). Consistent with a cell-intrinsic program, IL-33 is detectable in developing pLN as early as E17.5, before lymphocyte or DC arrival (Lenti, Genovese et al. 2022) and in Pi16^+^ universal fibroblasts proposed to give rise to diverse tissue fibroblast lineages (Buechler, Pradhan et al. 2021).

Given these findings, it was notable that LN FRC rapidly lost IL-33 transcription and protein ex vivo while retaining other FRC markers, reminiscent of the rapid loss of CCL19/21 and IL-7 expression in TRC upon culture (Link, Vogt et al. 2007). In epithelial cells IL-33 expression is regulated by AP-1 (Jun/Fos) (Raphael, Hassan et al. 2024) which can be triggered by TGF-β, itself a major driver of extracellular matrix and α-SMA expression in fibroblasts (Verrecchia, Tacheau et al. 2001, Verrecchia and Mauviel 2002). Given that TRC and MRC associate and probably deposit more extracellular matrix than BRC (Acton, Onder et al. 2021), TGF-β signaling in FRC may be worth testing in future as a regulator of homeostatic IL-33 expression.

IL-33 protein expression rose further in splenic TRC during LCMV infection, above the already high homeostatic baseline level, consistent with earlier bulk transcriptome analysis (Bonilla, Frohlich et al. 2012). Unexpectedly, nuclear IL-33 was higher in infected than in uninfected FRC within the same spleen, suggesting that infection initially boosts IL-33 protein expression rather than simply triggering its release. This increase was dependent on IFNAR-signaling in FRC (Figure S2B). Interferon-regulated elements are present in the IL-33 promoter, such as ISRE and GAS sites, offering a potential explanation for IFN-induced IL-33 expression observed in various human cell lines (Tsuda, Komine et al. 2017). However, in two murine cell lines the opposite IFN-γ-driven effects have been described (Kopach, Lockatell et al. 2014), pointing to differences in regulation based on experimental approaches, cell types or species. In situ, strong IFN-α staining appeared first in the marginal zone and later in the T zone, placing it adjacent to IL-33^+^ MRC and TRC, respectively, and supporting a direct role for early type I IFN in upregulating IL-33 ahead of its release. IRF7, an IFN-I effector molecule, has similarly been linked to increased IL-33 expression in antiviral responses, by others (Le Goffic, Arshad et al. 2011) and to a limited extent by us in this study (Figure S2B). However, the mechanistic details of IL-33 promoter regulation by IRF7 and other factors still need to be worked out.

IL-33 release is typically linked to lytic cell death via MLKL pores in necroptosis (Rose, Okragly et al. 2015, Shlomovitz, Erlich et al. 2019, Sasaki, Asanuma et al. 2021, Jeon, Gil et al. 2023, Luo, Lai et al. 2024) or gasdermin pores in pyroptosis (Chen, Chen et al. 2022, Yamagishi, Kamachi et al. 2022). In addition, Influenza A virus infection has been correlated with IL-33 release due to its lytic nature (Le Goffic, Arshad et al. 2011). Interestingly, our re-analysis of published scRNAseq data from FRC infected with the non-lytic LCM-virus showed increased transcripts for necroptosis (*Ripk3, Mlkl*), pyroptosis (*Casp11, GsdmD*), and plasma membrane rupture (*Ninj1*), potentially allowing the release of soluble IL-33 or chromatin-bound IL-33 from dying FRC (Travers, Rochman et al. 2018, Kayagaki, Kornfeld et al. 2021, Ramos, Hartenian et al. 2024). All of these transcriptional programs were strongly IFNAR-dependent, indicating that LCMV-activated FRC are transcriptionally primed for inflammatory cell death and may trigger IL-33 release through lytic cell death mechanisms.

To dissect IL-33 release mechanisms in vitro, we established IL-33 transduced FRC lines showing strictly nuclear IL-33 protein localization, thereby faithfully recapitulating naïve mouse and human LN/spleen FRC (Kallert, Darbre et al. 2017, Cayrol and Girard 2018, Aparicio-Domingo, Cannelle et al. 2021). IFN-α strongly upregulated MLKL in these FRC lines and further increased FRC death occurring upon necroptosis induction. Under these conditions we detected both cytoplasmic and extracellular IL-33, confirming efficient nuclear mobilization and release, as reported for other cell lines (Rose, Okragly et al. 2015, Shlomovitz, Erlich et al. 2019, Sasaki, Asanuma et al. 2021, Chen, Chen et al. 2022, Yamagishi, Kamachi et al. 2022, Jeon, Gil et al. 2023, Luo, Lai et al. 2024). While some mechanical and purinergic triggers drive vesicular, death-independent IL-33 release from epithelial cells (Kakkar, Hei et al. 2012), in our FRC lines, LCMV infection itself, TLR3/7 agonists, IFN-α alone, mechanical stress (Yoda1), or ATP, did not mobilize nuclear IL-33. Importantly, ATP’s lack of effect may reflect defective inflammasome assembly, as our line appears to express a truncated ASC form (data not shown), similar to ASC-deficient MEFs (Conos, Lawlor et al. 2016). Given our negative results based on in vitro analysis of FRC exposed to single inflammatory triggers, it may indicate that IL-33 release from FRC requires a cascade of signals that would allow for 1) IL-33 detachment from chromatin, 2) its translocation into the cytoplasm and 3) its release into the extracellular space; a process that seems to be occurring when FRC are primed with IFN-I followed by necroptosis induction.

In vivo, LCMV infection provides all signals needed for IL-33-dependent CD8^+^ T cell expansion and differentiation (Bonilla, Frohlich et al. 2012, Kallert, Darbre et al. 2017, Aparicio-Domingo, Cannelle et al. 2021, Marx, Kallert et al. 2023), allowing mouse mutants to be screened for pathways critical to IL-33 release. We monitored the antiviral CD8 T cell response in mice deficient for necroptosis and extrinsic apoptosis (*Ripk3^-/-^ Casp8^-/-^*), pyroptosis (*GsdmACDE^-/-^*), or plasma membrane rupture (*Ninj1^-/-^*). None showed reduced LCMV-specific CD8^+^ T cell expansion relative to WT mice, indicating that IL-33 release occurs efficiently in their absence, at least when each is studied individually. To specifically target FRC and partially interfere with multiple cell death pathways at once, we used *Ifnar^ΔCcl19Cre^* mice, since our previous findings showed that IFN-I regulates several cell death-related genes. Even in a sensitive competition assay, in which WT and *St2^-/-^* T cells were co-transferred, IL-33-dependent T cell expansion was intact in both WT and *Ifnar^ΔCcl19Cre^* hosts. Thus, IFNAR signaling in FRC, and the cell-death machinery it upregulates in vivo, is dispensable for FRC IL-33 release in this setting. Moreover, although in vitro assay such as freeze thaw necrosis or necroptosis, with or without IFN-I priming, drive IL-33 release by FRC, this is not the sole nor a necessary mechanism during LCMV infection in vivo, underscoring the limits of in vitro systems for capturing in vivo complexity.

A limitation of our study is that we cannot exclude a small population of undetected dying FRC supplying all the IL-33 needed for T cell expansion in vivo, since even sparse pyroptotic cells can release substantial IL-1β below the sensitivity of bulk LDH assays (Vande Walle, Kato et al. 2025). Several observations argue against this: 1) the various lytic cell death-deficient mouse models studied here showed no phenotype although they did in other disease settings (Lawlor, Murphy et al. 2024, Ramos, Hartenian et al. 2024); 2) hundreds of activated, IL-33 dependent T cells are present by day 4–6 pi, presumably requiring considerable IL-33 released by many FRC; 3) extracellular IL-33 bioactivity is very short-lived, requiring close proximity to the releasing cell; 4) activated immune cells produce large amounts of soluble ST2 decoy receptors, which limits IL-33 activity at a distance (Serve and Lohning 2026). Together, these arguments favor a model in which inflammatory cell death is not essential for IL-33 release by splenic WP FRC, and FRC may release bioactive IL-33 while alive.

A growing literature describes non-lytic, ‘unconventional’ secretion of cytokines lacking signal peptides or transmembrane domains, including all IL-1 family members and the related alarmin HMGB1. This release bypasses the classical ER-Golgi pathway, using pore translocation (e.g., gasdermins), ABC transporters, or vesicular routes such as secretory autophagy (Kim, Gee et al. 2018). It may allow very rapid cytokine release upon stress sensing, though many aspects remain unsolved. One candidate, the cargo receptor TMED10, has been proposed to mediate IL-1 family secretion from living cells (Zhang, Liu et al. 2020, Wang, Huang et al. 2024). We observed increased *Tmed10* expression in FRC upon LCMV infection, while being only partly IFNAR-dependent (Figure S2B), warranting future study. Notably, our histological analysis never detected vesicular IL-33 in FRC during LCMV infection, both in vitro and in vivo: IL-33 remained strictly nuclear, and IL-33^+^ FRC density in the T zone did not decline. These observations argue against wholesale release but do not exclude low-level secretion that static imaging may miss, especially if nuclear IL-33 is continuously replenished.

Mechanical stress during tissue remodeling is another proposed trigger of non-lytic IL-33 release (Kakkar, Hei et al. 2012, Zhang, Liu et al. 2020) and may be relevant because expanding T zones physically stress the FRC network, and FRC are known mechanosensing cells (Acton, Onder et al. 2021). However, Piezo1 activation in our FRC line did not induce IL-33 release, although preliminary evidence shows the cells reacted with shape change and nuclear YAP translocation. In vivo confirmation with FRC-specific Piezo1-deficient mice is warranted, bearing in mind that PIEZO1 activation may itself induce apoptosis (Guo, Wen et al. 2026), thereby inactivating IL-33.

Together, our data support a model in which splenic FRC release IL-33 upon LCMV infection largely independently of inflammatory cell death, and with delayed kinetics, contrary to the prevailing paradigm of immediate, lysis-driven IL-33 release in barrier tissues. Lytic pathways, though sufficient in vitro, appear dispensable or redundant in vivo, and would in any case compromise the tissue integrity and function that FRC maintain, including for antiviral immunity. We propose that structural cells in SLO, such as FRC, may release IL-33 via an unconventional, non-lytic pathway. Identifying this mechanism is an interesting avenue for future work, as it may allow regulation of beneficial or harmful IL-33-driven adaptive immune responses.

## Materials and methods

### LN FRC isolation and establishment of cell lines

To obtain fibroblastic cell lines, peripheral LN (axillary, brachial and inguinal) were harvested from WT and *Il33^-/-^* mice, cut in small pieces and enzymatically digested within 2ml of a RPMI 1640 medium containing 2% (v/v) fetal calf serum (FCS), 0.3 mg/ml Collagenase P (Roche), 0.8 mg/ml Dispase II (Sigma Aldrich), and 0.1 mg/ml DNase I (Roche), for 20 min at 37°C with gentle stirring. After this first incubation, fragments were gently dissociated using a 1 ml pipette and allowed to settle for 30 seconds. The supernatant (SN) with the cell suspension was transferred to a collection tube containing cold PBS supplemented with 2% FCS and 5 mM EDTA. 1 ml of fresh digestion media was added to the remaining tissue fragments, which were incubated for an additional 10 minutes at 37°C under stirring. The single-cell suspension recovered was added to the collection tube containing the first digestion SN. Cells were washed and then stromal cells enriched using anti-CD45^+^ beads (Biolegend, Mojo) according to manufacturer’s recommendation. To generate FRC lines, the recovered cells were cultured in DMEM containing 10% FCS over several weeks to lose endothelial cells and any contaminating immune cells, until they reached a homogenous morphology. Their fibroblastic identity and purity were controlled by flow cytometry (CD45^-^, CD31^-^, Pdpn^+^, CD140b^+^).

### Generation of FRC lines transduced lentivirally with murine IL-33

Lentiviral vectors of the LEgw3FIP type (pRRL-EF1a-gw3F-IRES-PuroR) (Bigenzahn, Collu et al. 2018) and containing sequences for full-length murine IL-33 or full-length murine IL-33 with a C-terminal HA-tag were designed and purchased from Vector Builder. Lentiviral transduction was performed as previously described (Bernaleau, Drobek et al. 2025). Briefly, HEK293T cells were transfected with full length IL-33-encoding lentiviral vectors or an empty vector, along with packaging plasmids psPAX2 and pMD2.G (Addgene) as well as polytethylenimine (Sigma, #408727). 6h post transfection the medium was changed with fresh RPMI, supplemented with 10% (v/v) FCS and antibiotics (100 U/ml penicillin, 100 μg/ml streptomycin). After 48h, virus-containing SN were harvested, filtered through 0.45-μm polyether sulfone filters (Millipore) and supplemented with 5 μg/ml polybrene (Sigma, #TR-1003-G) for infection. *IL-33^-/-^* FRC lines were infected by spin infection (2,000 rpm, 45 min, at room temperature). 24h later, cells were washed and then selected with Puromycin (2μg/ml) for several days.

### Cell culture and treatments

50,000 cells were seeded in 12 well plates and cultured overnight before treatment. Next day stromal cell were treated in RPMI containing 10% FCS with LCMV-cl13 multiplicity of infection (MOI) 10, IL-6 (0.1µg/ml; Peprotech, #2016-16), IL-1β (0.01µg/ml; Biolegend, #575102), IFN-γ (0.01µg/ml; Peprotech, #351-05), IFN-α (0.05µg/ml; Biolegend, #752802), Poly(I:C) (5 µg/ml; Invivogen, tlrl-pic), 5-ppp-RNA (0.1 µg/ml; Invivogen, tlrl-3prna), ATP (0.2 µg/ml; Sigma, #A6419), Yoda1 (10 µg/ml; Tocris, #5586), Necroptosis mix: AZD5582(0.5µM; Lubioscience, #s7362-1G), TNF-α (0.1 µg/ml; Peprotech, #315-01A), Z-VAD-FMK (10µM; Invivogen, tlrl-vad), Necrostatin-1 (50µM; Sigma, #N9037), Necrosulfonamide (10ug/ml; Merck, #480073), Necrosis (3 cycles of Freezing at -80°C followed by thawing at 37°C). After treatments, SN and cells were recovered separately and stored at -20°C for downstream analysis.

### IL-33 ELISA and LDH analysis

Cell culture SN of control and treated cells was harvested and their IL-33 protein levels determined using a mouse IL-33 Duoset ELISA kit (R&D Systems, DY3626) according to the manufacturer’s instructions. Lactate dehydrogenase (LDH) was measured in cell culture SN to quantify cell viability using the Cytoquant LDH assay (Invitrogen, Thermo-Fisher Scientific) following the manufacturer’s instructions and expressed as a percentage of live cells after normalization to untreated control cells.

### Chamber slides

5,000 to 7,000 cells were seeded in chamber slides in RPMI 10% FCS at 37°C overnight then used either without stimulus to stain and localize IL-33 expression or stimulated with necroptosis mix with or without necrostatin-1. After treatment, cells were fixed for 15 min in 1% PFA and stained similar to cryosection. Images were acquired using a Zeiss Axiovision Upright and treated with ImageJ (Schneider, Rasband et al. 2012). Used antibodies are listed in the tables 2 and 3.

### Immunofluorescence microscopy analysis

Murine tissues were fixed in 1% paraformaldehyde (PFA) (Santa Cruz) for 4 hours at 4°C, followed by overnight incubation at 4°C in 30% sucrose in PBS before frozen in Tissue-Tek OCT compound (Tissues-Tek) embedding. Cryosections (8 μm thick) were prepared using a Cryostat (CryoStar NX70; Thermo Fisher Scientific), and immunostaining was conducted using the primary and secondary antibodies (Tables 2-3). Antibody dilutions were prepared in PBS buffer containing 0.1% bovine serum albumin (BSA), 1% mouse serum (M5905, Sigma Aldrich), and 1% normal donkey serum (D9663, Sigma Aldrich) with or without 0.1% Triton X100 (Sigma Aldrich). Slides were mounted with Fluoroshield mounting medium (Sigma Aldrich) and imaged using a NanoZoomer S60 slide scanner (Hamamatsu). IL-33 Quantification was done in Qupath v0.5.1 (Bankhead, Loughrey et al. 2017) and data were analyzed and visualized in R ggplot2 (Wickham 2016).

### Mouse models and infections

C57BL/6JOlaHsd mice were obtained from Envigo (Horst, Netherlands). *Il33^gfp/gfp^* mice obtained through the RIKEN Center for Developmental Biology (Acc. No. CDB0631K) (Oboki, Ohno et al. 2010) have a GFP replacing the N-terminus of the Il33 coding sequence in exon 2; they had been crossed to the ZP3-cre germline deleter strain to remove the neomycin cassette (Kallert, Darbre et al. 2017). *Ifnar1^flox/flox^* (Barchet, Cella et al. 2002) mice were crossed with Ccl19-Cre (Chai, Onder et al. 2013) mice, all on a C57BL/6J background. *Tcrbd^-/-^, Rag1^-/^* and *Igh-J^-/-^* mice were on a C57BL/6 background; CD11c-DTR depleted B6 mice were obtained from bone marrow chimeras as previously reported (Alouche, Cannelle et al. 2026). These mice were used for histology analysis. *Ripk3^-/-^ Caspase 8^-/-^* B6 mice were kindly provided by G. van Loo (Unit Cellular and Molecular (Patho)physiology - VIB Inflammation Research Center, Ghent). *Ripk3^-/-^ Caspase 8^-/-^* were used between 6-7 weeks of age to exclude effects by the lympho-accumulation phenotype (Kaiser, Upton et al. 2011). Heterozygous *Ripk3^-/-^ Caspase 8^+/+^* were obtained after crossing with C57BL/6JOlaHsd mice. *GsdmACDE^-/-^* (Fattinger, Maurer et al. 2023) and *Ninj1^-/-^* (Degen, Santos et al. 2023) B6 mice were kindly provided by Petr Broz. P14 WT CD45.1 and P14 *Il1rl1^-/-^* CD45.1.2 B6 mice were kindly provided by Werner Held and Daniel Pinschewer, respectively. For viral infection experiments, mice were infected intravenously with LCMV-WE (kindly provided by Werner Held) at a dose of 200 PFU and analyzed 8 days post-infection. Mice were typically used at 8-12 weeks of age, except for *Ripk3/caspase8^-/-^* mice which were analyzed at 6-7 weeks of age. All mice were housed in individually ventilated cages in the specific pathogen-free animal facility and experiments were approved by the cantonal and Swiss federal veterinary office (Permissions VD1612 and VD3196).

### Adoptive cell transfers and viral infections

For adoptive cell co-transfers, splenocytes were recovered from P14 WT CD45.1 and P14 *Il1rl1^-/-^* CD45.1.2 B6J mice and CD3^+^ T cells enriched using the Mojo Sort mouse CD3 T cell isolation kit (Biolegend). 2,000 CD3^+^ cells of each mouse strain were mixed in equal number and administered iv. in the tail vein of B6J recipient mice. The day after, mice were infected iv. with LCMV-WE (200 pfu). Expansion of the co-transferred cells was analyzed by flow cytometry 8 days after infection.

### Peptide restimulation and cytokine analysis

To analyze IFN-γ and TNF-α production by T lymphocytes ex vivo, splenocytes were recovered from naïve and LCMV infected mice, seeded in 96 well plates and stimulated in vitro with 1 µM of gp33 and gp276 peptides (EMC microcollections) for 4 h at 37°C. 1 hour after peptide restimulation, Brefeldin A (5 µg/ml, Biolegend) was added to the culture medium. After 4 h of incubation at 37°C, cells were harvested, washed, and labelled with T cell surface markers and intracellular cytokines for flow cytometric analysis (Table 1).

**Table 1.** Antibodies for Flow cytometry.

| **Antibody raised in** | **Antibody raised against** | **Antibody target** | **Fluorochrome** | **Clone** | **Isotype** | **Supplier** | **Catalog** |
|---|---|---|---|---|---|---|---|
| Rat | Mouse | CD19 | BV605 | ID3 | IgG2a | BD Biosciences | 563148 |
| Arm Hamster | Mouse | TCRb | BV711 | H57-597 | IgG | BioLegend | 109243 |
| Rat | Mouse | CD8a | BV785 | 53-6.7 | IgG2a | BioLegend | 100750 |
| Rat | Mouse | CD4 | PerCP-Cy5.5 | RM4-5 | IgG2a | eBioscience | 45-0042-82 |
| Rat | Mouse | IFNg | PE | XMG1.2 | IgG1 | eBioscience (Thermo F.) | 12-7311-82 |
| Rat | Mouse | TNFa | PE-Cy7 | MP6-XT22 | IgG1k | eBioscience (Thermo F.) | 25-7321-82 |
| Mouse | Mouse | CD45.1/Ly5.1 | FITC | A20.1 | IgG2a | Home-made 2009 |  |
| Mouse | Mouse | CD45.2/ Ly5.2 | BV421 | 104 | IgG2a | BD Horizon | 562895 |
| Rat | Mouse | CD62L | BUV805 | MEL-14 |  | BD Pharmingen | 569201 |
| Rat | Mou/Hum | CD44 | PE-Cy5 | IM7 | IgG2b | eBioscience | 103010 |

### Flow cytometric analysis

Cells were blocked with anti-CD16/32 and then stained with antibodies diluted in flow cytometry buffer containing PBS, 2% FCS and 2mM EDTA. After staining, cells were washed and fixed with 1% PFA. All the used antibodies are listed in table 1. Dead cells were excluded using the viability dye zombie aqua (Biolegend). For intracellular cytokine staining, cells were fixed and permeabilized using the cytofix/cytoperm kit (BD Biosciences). Data were acquired on a LSRII flow cytometer (BD Biosystems) and analyzed with FlowJo v10 software (BD Biosciences).

### Single cell RNA-seq data analysis

Raw count matrices were accessed from a publicly available dataset deposited in the Array Express database (www.ebi.ac.uk/arrayexpress) with curation and experiment ArrayExpress accession number E-MTAB-8906 (www.ebi.ac.uk/arrayexpress/experiments/E-MTAB-8906). The initial processing of sequencing files was performed using Cell Ranger (5.0.1), with the Ensembl GRCm39 release as reference. The scRNA-seq Cellranger outputs were processed, explored and visualized using Trailmaker (Parse Biosciences). Data integration was done using Seurat V4. To extract FRC data, we excluded lymphocytes and vessels from the analysis based on their expression of *Ptprc* and *Pecam1*, respectively. The remaining cells in each sample (WT naïve, WT infected day 3, *Ifnar^Ccl19Crefl/fl^* naïve, *Ifnar^Ccl19Crefl/f^* infected day 3 were kept for downstream analysis as total FRC.

### Western blot analysis

100,000 cells were plated in 6 well plates overnight, the next day cells were either left untreated or treated with IFN-α (0.05µg/ml; Biolegend, #752802) for 24h. Then, cells were lysed with 1× LDS NuPage sample buffer diluted in 66 mM Tris-HCl pH 7.4 with 2% SDS, supplemented with 10 mM DTT. Samples were boiled at 95 °C for 7 min then separated on 12% Tris-Gly SDS-PAGE gels and transferred to nitrocellulose membranes. Membranes were blocked in 5% milk in TBS-T, then incubated with primary antibodies (Table 2). Membranes were washed in TBS-T before incubation with HRP-conjugated secondary antibodies (Table 3) and finally developed using chemiluminescence (SuperSignal West Pico PLUS Chemiluminescent Substrate, Thermo Fisher Scientific, #34580) on an iBright digital imaging system.

**Table 2.** Antibodies for Histology/Western blot.

| **Host species** | **Reactivity** | **Antibody target** | **Clone** | **Isotype** | **Supplier** | **Catalog** |
|---|---|---|---|---|---|---|
| Goat | Mouse | IL-33 | polyclonal | IgG1 | R&D systems | AF3626 |
| Rabbit | Mouse | IL-33 | EPR17831 | IgG | Abcam | AB187060 lot: 1072746-38 |
| Rabbit | Mouse | Desmin | Polyclonal | IgG | Thermo Fisher | PA5-16705 |
| Goat | Mouse | Desmin | Polyclonal | IgG | Thermo Fisher | PA5-19063 |
| Arm. Ham. | Mouse | CD3e | 145-2c11 | IgG1 | Home-made |  |
| Rat | Mouse | CD45R/B220 | RA3-6B2 | IgG2a | Home-made |  |
| Rat | Mouse | CD140b/PDGFRb | APB5 | IgG2a | eBioscience | 14-1402 |
| Rabbit | HA | HA tag | EPR22819-101 | IgG | Abcam | ab236632 |
| Goat | Mouse | CCL21/SLC | Polyclonal | IgG | R&D systems | AF457 |
| Mouse | Mouse | SMA (a-Smooth Muscle Actin) | 1A4 | IgG2a | Sigma-Aldrich (Merck) | C 6198 |
| Rabbit | Mouse | IFNα | Polyclonal | IgG | PBL assay science | 32100-1 |
| Chicken |  | GFP | Polyclonal |  | Abcam | AB13970 |
| Rabbit | Mouse | phospho-MLKL | D6E3G | IgG | Cell Signaling | 37333 |
| Rat | Mouse | LCMV-NP | VL-4 | IgG2a | BioXCell | BE0089 |
| Rat | Mouse | MLKL | 3H1 | IgG | Merck | MABC604 |
| Rabbit | Mouse | Ripk3 | Polyclonal | IgG | Novus Biologicals | NBP-77299 |
| Mouse | Mouse | Histone H3 | 96C10 | IgG1 | Cell signaling | 3638 |

**Table 3.**
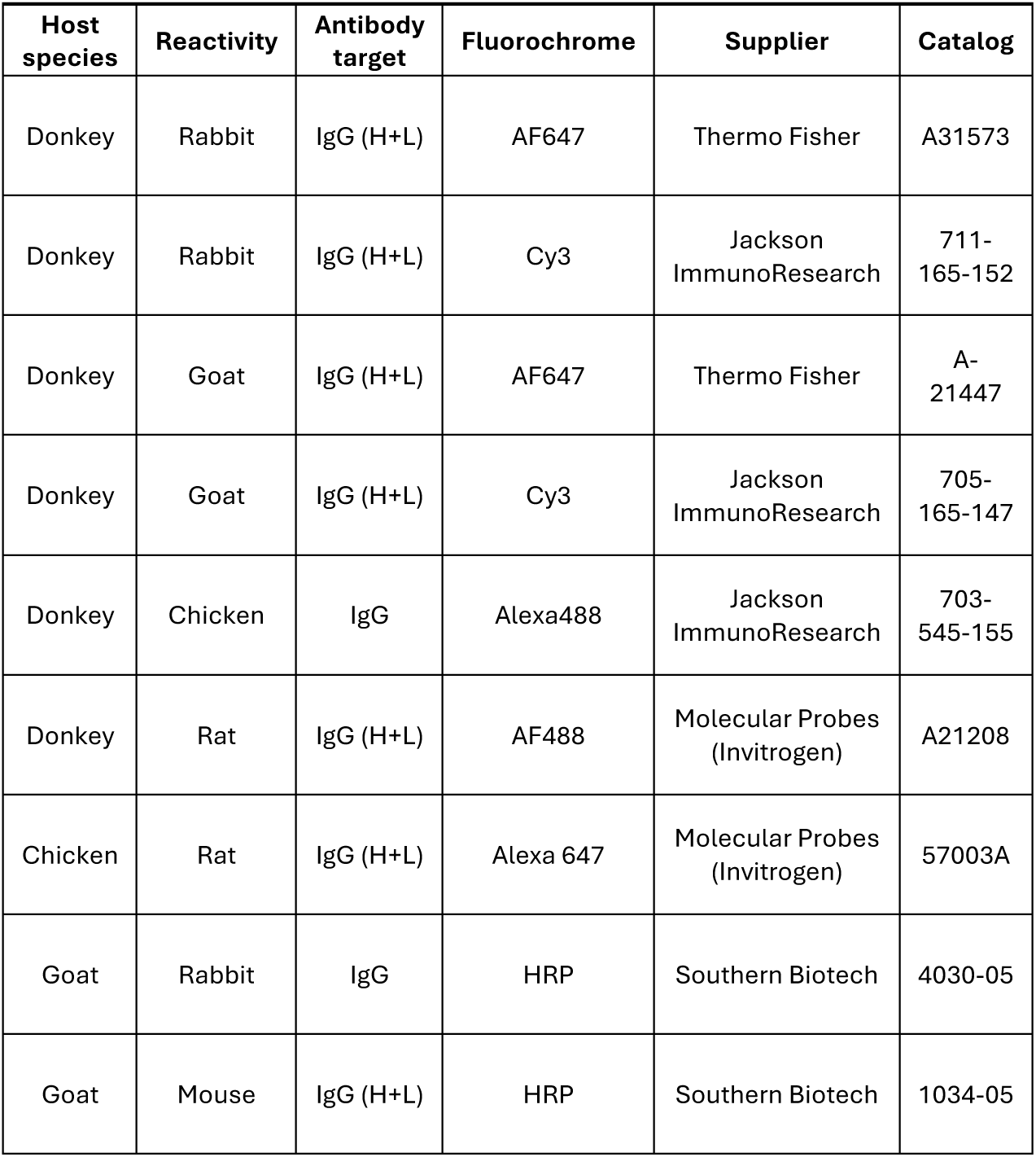
Secondary antibodies.

### Statistics

For statistical analysis, GraphPad software (v10) was used. Two groups comparison were done by Two-tailed unpaired Student’s t-test for normally distributed datasets or Non-parametric Mann-Whitney U test. Multiple groups comparison was done by ANOVA with Sidak’s or Tukey’s post-test. P values were considered significant if P≤ 0.05 (*), P≤ 0.01 (**) and P≤ 0.001 (***); comparisons without notation are statistically not different.

### Data and Code availability

This manuscript did not generate new genetic datasets or codes. Any additional information required to reanalyze data reported in this paper is available from the lead contact upon reasonable request.

## Acknowledgements

We thank Marija Jokić, Naïma Böllenrücher, Leonor Morgado and Stéphanie Favre for technical help; Francisco Sala de Oyanguren and Florence Morgenthaler for technical help and expertise with flow cytometry and cellular imaging equipment, respectively; Werner Held and Gert van Loo for valuable tools; Jasmin Simi Zhang and Sundos Abu Sanad for preliminary experiments; the Luther lab for continuous support and useful discussions; Jan-Pieter Eversdijk and Andrew Oberst for critical reading of the manuscript. This study was supported by Swiss National Science Foundation grants IZSEZ0_192942/1 to R. Stokes Peebles, and CRSII3_160772/1 as well as 310030_185226/1 to S.A.L.

## Author contribution

S.A.L. and J.A.V. designed the study and experimental approaches, supervised work and reviewed data. J.A.V. and L.S. planned and performed most experiments and analyzed data. A.K., L.B., M.D., E.B., and A-F.M. generated tools or performed select experiments along with data analysis; R. Stokes Peebles for preliminary experiments and discussions; N.A., P.B., B.L., M.R., and D.D.P. provided tools and advice, and reviewed data. J.A.V. and S.A.L. wrote the manuscript and S.A.L. acquired fundings. All authors provided critical feedback to the manuscript.

