## Supplemental Figures for "Lymphoid organ fibroblasts release IL-33 independently of intrinsic type I interferon signaling and lytic cell death pathways to sustain antiviral CD8 T cell responses"

### Supplementary figures and figure legends


Villegas et al.


**Supplementary Figure 1. IL-33 protein staining in the spleen is specific and limited to fibroblasts.**

Adult spleen sections were analyzed by IFM for IL-33 protein and other indicated markers on various mouse strains. **A-B)** Co-stain of B cells (B220) and nuclei (DAPI) with either **(A)** a polyclonal goat anti-IL-33 or **(B)** a monoclonal rabbit anti-IL33 antibody on spleen sections from adult WT and $\textit{IL-33}^{-/-}$ mice. **C)** Spleen sections from neonatal WT mice (days 2.5, 5.5, and 8.5 after birth) co-stained for Desmin and alpha Smooth Muscle Actin (α-SMA). **D)** Spleen sections from 7-8 weeks old WT, B cell deficient mice ($Jh^{-/-}$) and T cell deficient ($Tcrbd^{-/-}$) mice co-stained for Cd140b. Scale bar: 100μm. Images are representative for multiple mice (N ≥ 3) and tissues.

**Supplementary Figure 2. LCMV-infected FRC retain IL-33 protein expression in the spleen.**

**A)** Representative IFM images from spleen sections of LCMV WE-infected WT mice at day 0, 3 and day 4 post-infection stained for IL-33, Desmin and LCMV-NP expression. **B)** Reanalysis of single cell mRNA data of pLN-derived FRC ($\text{CD45}^{-}\text{PDPN}^{+}\text{EYFP}^{+}$) from $Ifnar1^{\Delta Ccl19Cre}$ versus littermates control mice, either or on d3 after subcutaneous LCMV-Arm infections (Perez-Shibayama, Islander et al. 2020). Dot plot showing gene expression levels (as in figure 2). Scale bar: 50μm.

**Supplementary Figure 3. Controls and screening assays for IL-33 protein detection and release in pLN FRC lines.**

**(A-C)** IFM analysis of cultured pLN FRC for the indicated markers. Representative images from staining with two distinct mIL-33 antibodies on: **A)** ex vivo pLN FRC of $IL33^{gfp/+}$ mice cultured for 48h or 7 days; **B)** non-transduced $IL33^{gfp/+}$ or $\textit{IL-33}^{-/-}$ FRC lines; **C)** mIL-33 transduced $\text{IL-33}^{-/-}$ FRC line (FRC-IL33tg) infected in vitro with LCMV-WE (Multiplicity of infection, MOI: 2.5) versus uninfected control cells. **D-E)** Screening for mediators of IL-33 release from pLN FRC by measuring mIL-33 by ELISA assay in cell culture s of FRC-IL33tg cells treated for 24h with: **D)** Poly(I:C) or 5-ppp-RNA, versus necrosis (by freeze-thaw) as positive control. **E)** ATP or Yoda1 versus necrosis (freeze-thaw). Data are expressed as mean ± SEM. All data are representative of at least 2 independent experiments.

**Supplementary figure 4. Analysis of splenic IL-33 expression in necroptosis-deficient mice and antiviral T cell responses in mice deficient in mediators of cell death.**

**A)** Representative IFM images of spleen sections from naïve $Ripk3^{-/-}$ $Casp8^{+/+}$ and $Ripk3^{-/-}$ $Casp8^{-/-}$ mice stained with antibodies for IL-33 and Desmin. **B-E)** Flow cytometry analysis of LCMV-specific $CD8^+$ T cells on day 8 after infection. **B)** Representative example of gating strategy for LCMV-specific $CD8^+$ $TCRb^+$ T cells in WT spleen, including the gp33- or gp276-specific $TCR\beta^+$ cells, or the intracellular IFN-γ and TNF-α expression after peptide restimulation in vitro. **C-E)** Frequencies of gp33-or gp276-$tetramer^+$ $CD8^+$ T cells in spleens of: **C)** WT versus $Ripk3^{-/-}$ $Casp8^{+/+}$ and $Ripk3^{-/-}$ $Casp8^{-/-}$ , **D)** WT versus $GsdmACDE^{-/-}$ mice or **E)** WT versus $Ninj1^{-/-}$ mice. **C,E)** Pooled data of 2 independent experiments with a total of n≥4. **D)** Shown is one representative experiment of 2 independent experiments performed (total of n≥4). Data are expressed as mean ± SEM.

### Supplementary Figure 1

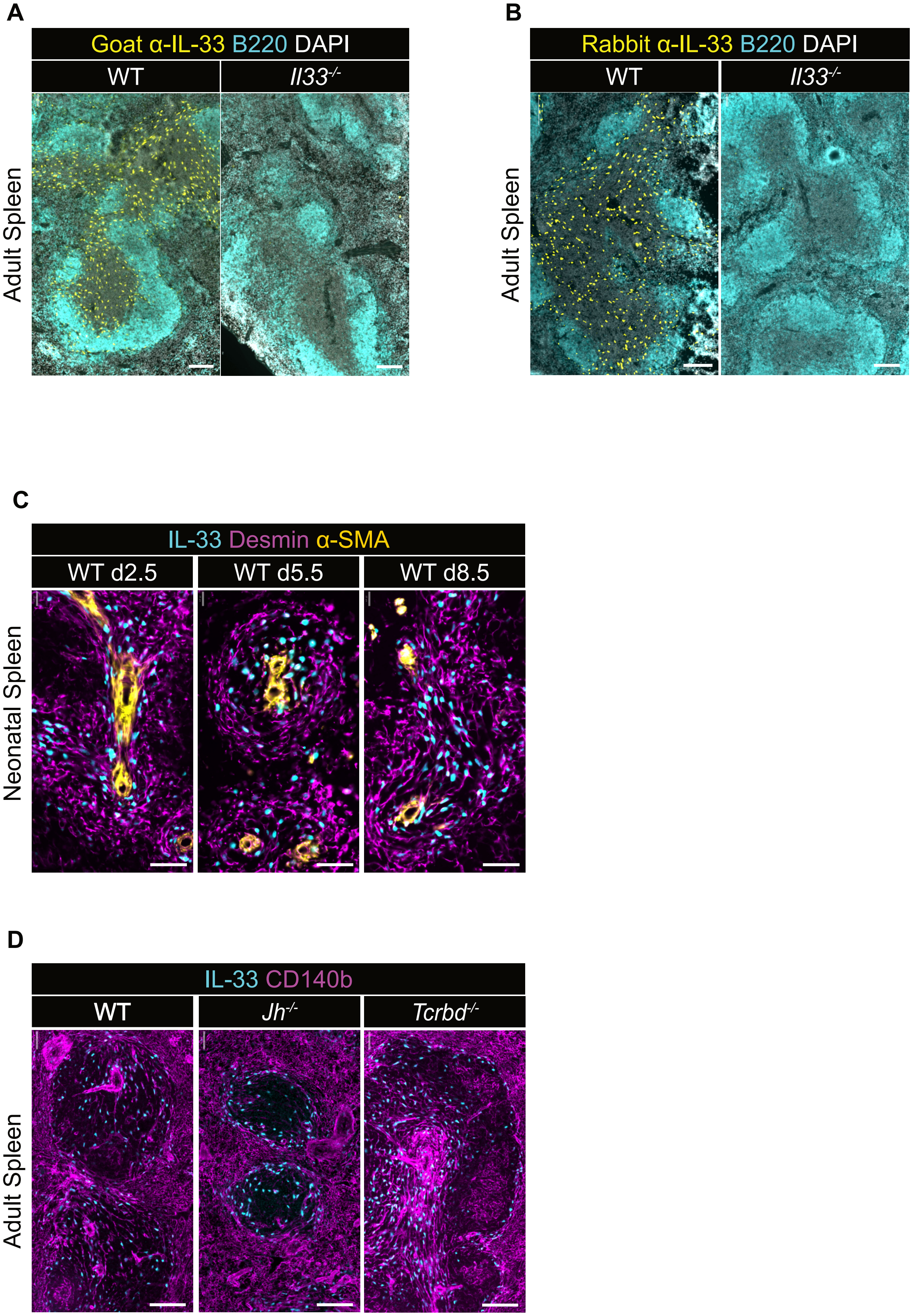

### Supplementary Figure 2

**A**

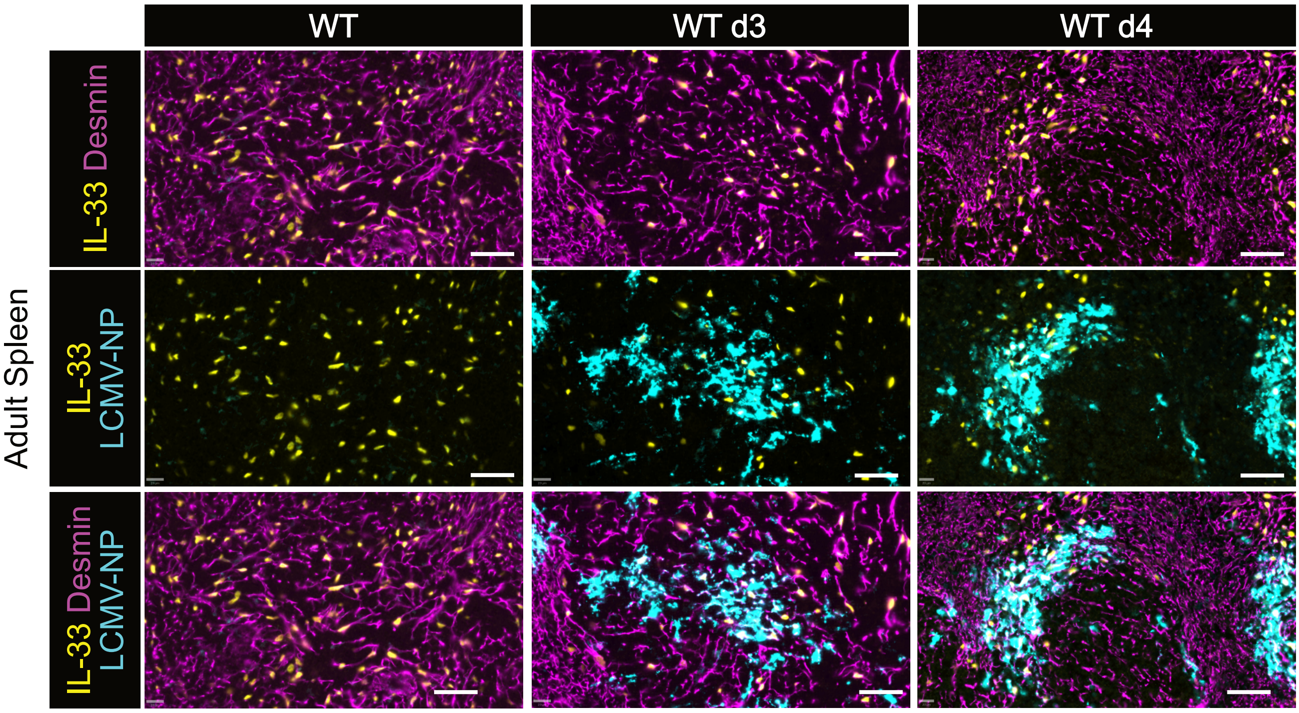


**B**

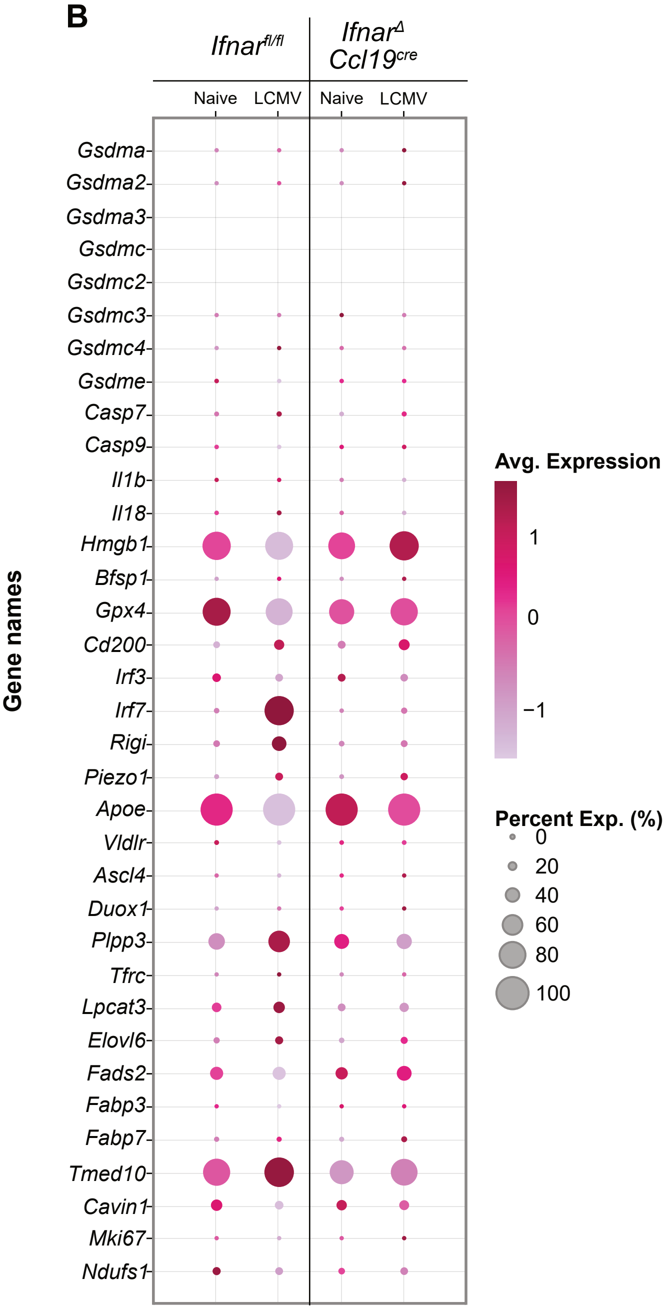

### Supplementary Figure 3

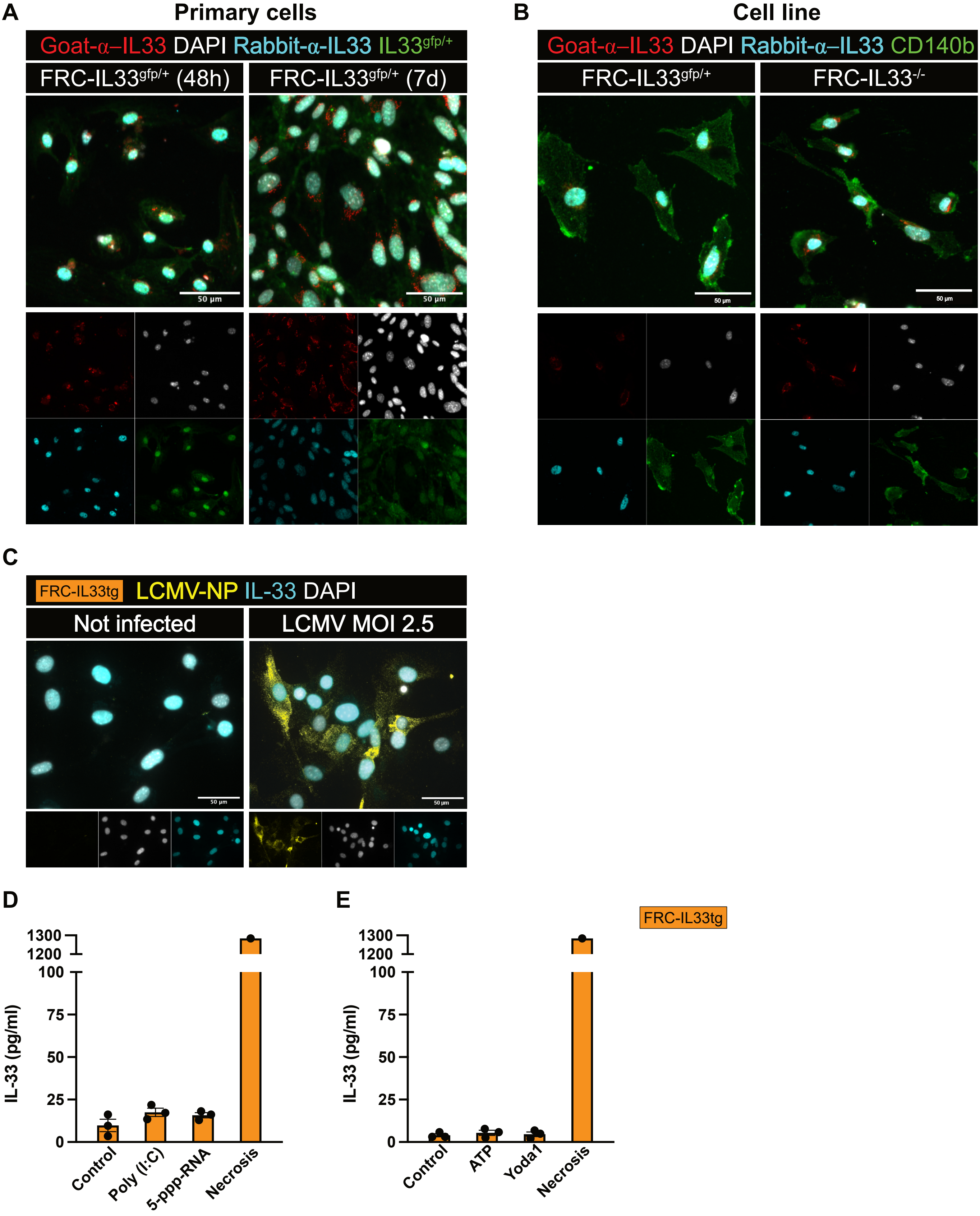

### Supplementary Figure 4

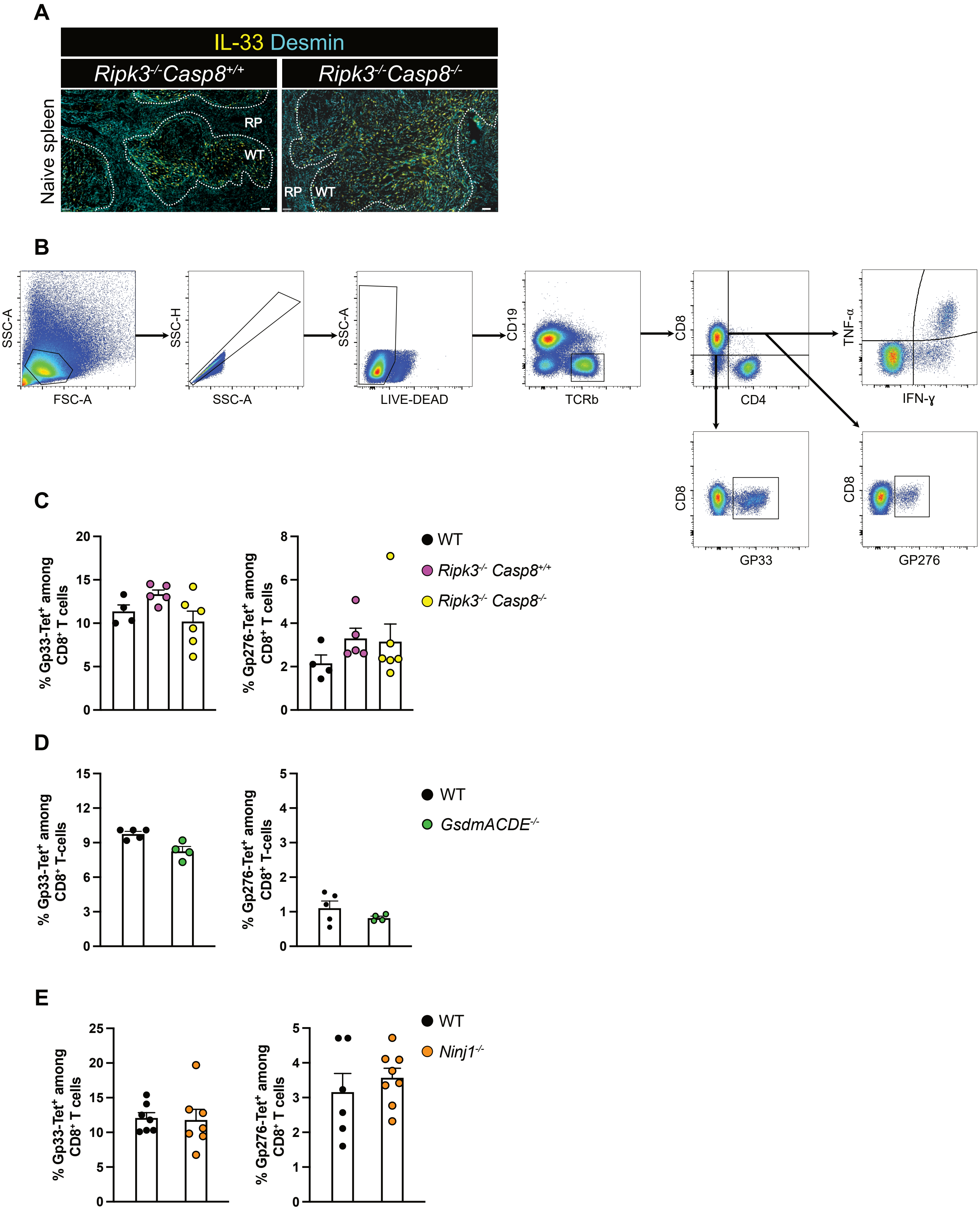
